# Boil-sterilizable robust miniprotein condensates programmed by orthogonal interactions for intracellular delivery

**DOI:** 10.64898/2026.12.08.772173

**Authors:** Ying Ou, Shuhui Li, Gonglu Liu, Runde Wang, Ruhong Zhou, GuoZhen Wang

**Author notes:** Correspondence: GuoZhen Wang.

## Abstract

Biomolecular condensates are attractive programable soft materials, but they face a fundamental trap: shared structural and binding interactions couple cargo release to condensate dissolution, rendering condensates too fragile for sterilization, storage and redeployment. Here we resolve this trade-off by designing STAND (Sterilize-And-Deliver) miniproteins with an orthogonal interaction architecture. Aromatic interactions create a stable scaffold, while tunable electrostatics control reversible cargo exchange without compromising condensate integrity. STAND condensates remain functional after boiling, drying-rehydration, and repeated freeze–thaw cycling, enabling a boil-to-sterilize-and-deliver workflow that preserves delivery activity after bacterial decontamination. STANDs outperform benchmark protein delivery reagents under both standard and heat-stress conditions, with 15-fold greater efficiency post-desiccation. In vivo, STAND delivers intact protein into NeuN⁺ spinal cord neurons, a refractory target for macromolecular delivery. Sequence scrambling reveals that composition and charge density more than precise residue order dictate activity, defining a generalizable design grammar for robust condensate carriers, with broad potential to advance intracellular delivery, neurotherapeutics, and synthetic biology.

## Introduction

Biomolecular condensates have emerged as a compelling class of programmable soft materials, promising responsive, mesoscale compartmentalization without covalent constraint.^1, 2^. This unique combination of molecular specificity and liquid-like dynamics has driven interest in protein condensates as intracellular carriers^3–8^, therapeutic depots^9–11^, and synthetic cellular architecture engineering^12^. Yet, a condensate-based carrier that is useful beyond idealized in vitro settings must satisfy a far more demanding set of criteria than phase separation alone^13^. It must preserve mesoscale organization through purification, storage, transport, and reconstitution, tolerate realistic handling stresses, and still release cargo efficiently within the complex milieu of cells and tissues.

A fundamental materials failure mode limits the utility of most condensate systems: the same cohesive interactions that phase-separate the scaffold also cage the client^3–6, 14^. Structural persistence and cargo exchange are therefore mechanistically coupled. Interactions strong enough to preserve scaffold integrity typically trap cargo too tightly, while interactions permissive enough for release render the compartment vulnerable to disassembly under mild stress. Consequently, the operational window for these materials collapses with modest excursions in ionic strength, pH, or temperature^15–27^. Attempts to overcome this problem often solve one limitation by worsening another; driving condensates toward arrested or crosslinked states may improve persistence, but it extinguishes the very liquid-like dynamics required for reversible client exchange^16, 28^. Resilience to standard processing workflows, such as boiling, repeated freeze-thaw cycling, and dehydration, therefore remains almost entirely absent from the condensate toolkit, limiting the translation of these assemblies into deployable soft matter ^13, 29^. What the field still lacks, therefore, is a general design framework that decouples structural persistence from client exchange, enabling protein condensate materials that are simultaneously persistent, triggerable, and operationally robust.

Breaking the trade-off requires a different design logic. This inherent fragility, we reasoned, stems from a fundamental lack of interaction orthogonality. In protein condensate systems, the molecular features governing phase stability (e.g., aromatic stacking, hydrophobic burial) are exactly the same variables dictating cargo affinity. We hypothesized that if scaffold persistence and cargo exchange could be encoded in distinct, independently tunable chemical motifs, these conflicting demands might be decoupled. Such a framework would enable condensates that is simultaneously liquid-like, logistically robust, and capable of repeated loading and release cycles without loss of carrier identity.

Here, we rationally designed STAND (Sterilize-And-Deliver) miniproteins, a class of cationic building blocks that implement an orthogonal scaffold-and-gate architecture to decouple condensate stability from cargo exchange. We demonstrate that this decoupling enables the facile self-purification of STAND via its intrinsic phase separation and confers remarkable resilience against industrial-grade physicochemical stresses. Specifically, STAND condensates maintain their droplet state across extreme temperature gradients, from liquid nitrogen to boiling, and endure harsh washing conditions, including 6 M urea, 2 M GdmCl, pH 4-11, 0-2 M NaCl. Crucially, they retain full delivery competence after boiling, repeated freeze–thaw cycling, and dehydration-rehydration, supporting a highly practical, boil-to-sterilize-and-deliver workflow. Compared to benchmark protein delivery reagents, STAND exhibited superior operational robustness, achieving a 15-fold higher delivery efficiency following desiccation. Notably, in vivo evaluations confirmed that STAND successfully delivers intact proteins directly into spinal cord neurons, a notoriously refractory target. Furthermore, using sequence-scrambling constructs, we defined a generalizable design grammar, revealing that condensate carrier activity is governed predominantly by amino acid composition and positive charge density rather than exact residue order. Together, by resolving the longstanding tension between environmental robustness and functional dynamism, this orthogonal design establishes STAND not merely as a single optimized construct, but as a transferable blueprint for engineering operationally resilient soft-matter carriers.

## Results

### Orthogonal interactions decouple scaffold stability from cargo release

To implement interaction orthogonality in a minimal condensate carrier, we designed a compact, aromatic-rich miniprotein that we term STAND (STerilize-ANd-Deliver). In parallel, we constructed STAND-m1, a residue-order-scrambled composition-matched variant. Both STAND and STAND-m1 were designed to encode orthogonal interaction modules: (i) a cohesion module that promotes phase separation through aromatic-mediated contacts (between histidine and tyrosine), including π–π and cation–π interactions and associated dispersion/hydrophobic contributions, and (ii) a cargo module in which positive charge enables electrostatic association with anionic protein and nucleic-acid surfaces (Fig. 1a). Structural modelling by AlphaFold^30^ suggests aromatic contact geometries between STAND molecules that are consistent with π-type interactions (Fig. 1b,c). In aqueous buffer, both STAND and STAND-m1 spontaneously self-assemble into micron-scale droplets visible by optical microscopy, consistent with a condensed liquid phase (Fig. 1d).

**Fig. 1:**
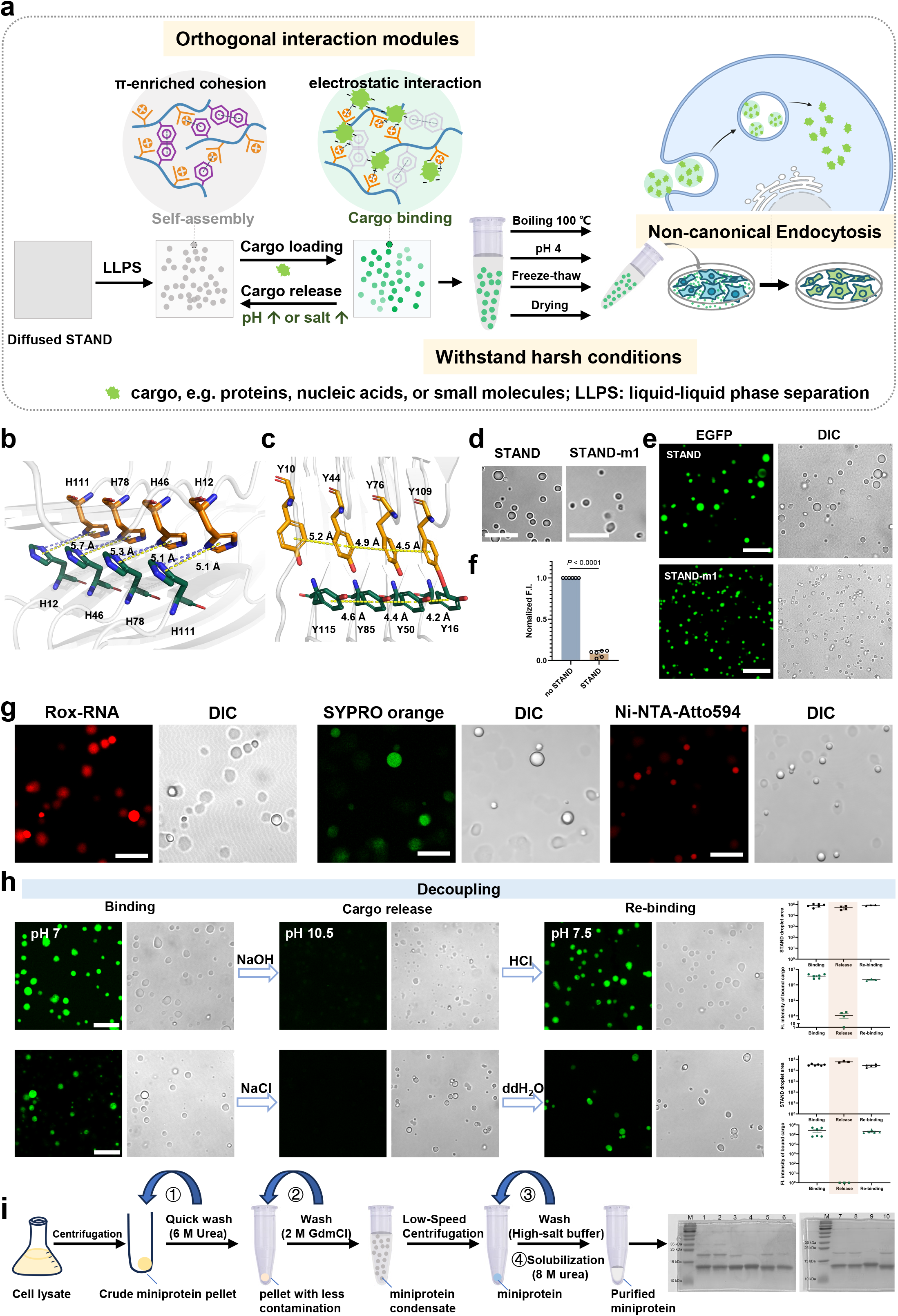
Orthogonal interaction design programs STAND miniprotein condensates. **a,** Design concept: orthogonal π-cohesion and electrostatics program a condensate carrier, in which a rationally designed cationic miniprotein self-assembles into STAND condensates that reversibly load cargos (proteins and nucleic acids), retain condensate integrity under extreme physicochemical stresses, and enable intracellular delivery. **b**, AlphaFold Multimer model illustrating a π rich intermolecular interface in STAND. Dashed lines mark representative His–His ring geometries consistent with π–π contacts; blue dashed lines indicate potential cation–π geometries when histidines are locally protonated. Distances (Å) denote aromatic ring separations. **c**, AlphaFold Multimer model highlighting clustering of Tyr side chains at intra- and inter-molecular interfaces, with representative edge to face aromatic geometries. **d,** Representative images showing the formation of STAND and STAND-m1 condensates. **e,** Representative confocal fluorescence images showing recruitment of 5 µM EGFP by 50 µM STAND and STAND-m1 condensates in 10 mM potassium phosphate buffer (pH 7.5) with 70 mM NaCl. **f,** Near-quantitative sequestration of 1 µM EGFP by 25 µM STAND condensates in 10 mM potassium phosphate buffer (pH 7.5) with 70 mM NaCl quantified by supernatant depletion. After condensate pelleting, EGFP fluorescence remaining in the soluble phase was measured by microplate reader (mean± s.d, two-tailed unpaired t-test, ns, not significant). **g,** Representative confocal fluorescence images showing enrichment of nucleic acids and small-molecule cargos (as labelled) within STAND condensates in PBS. **h,** Reversible, stimulus-controlled cargo exchange without STAND condensate dissolution. Representative images (left) and quantification (right) showing that EGFP protein partitions into STAND droplets at pH 7; increasing pH (NaOH, pH 10.5) or ionic strength (NaCl, 500 mM) releases EGFP into the dilute phase while droplets remain detectable by bright-field imaging, and reversal of the trigger (HCl or dilution with ddH₂O) restores EGFP recruitment. **i,** STAND condensation enabled, chromatography-free purification workflow: selective phase separation concentrates STAND from crude lysates. Following cell lysis, a crude miniprotein-containing pellet was collected by centrifugation and subjected to a sequential washing protocol. The pellet was first rapidly washed with 6 M urea, followed by a second wash with 2 M GdmCl, to selectively remove soluble and weakly associated contaminants while preserving the miniprotein-enriched phase. The resulting material was collected as a miniprotein condensate by low-speed centrifugation, washed with high-salt buffer, and finally solubilized in 8 M urea to obtain purified miniprotein. Lane M: Prestained Protein Marker (10-180 kDa); lane 1: STAND; lane 2: STAND-m3; lane 3: STAND-m9; lane 4: STAND-m1; lane 5: STAND-m6; lane 6: STAND-m8; lane 7: STAND-m2; lane 8: STAND-m4; lane 9: STAND-m5; lane 10: STAND-m7. Scale bars, as indicated in panels (10 µm for d,e,g,h).

The condensates act as cargo carriers, sequestering proteins (Fig. 1e), nucleic acids and small molecules, including SYPRO Orange and Ni-NTA-Atto594 (Fig. 1g). Pre-formed condensates of STAND (Fig. 1e,f) and STAND-m1 (Fig. 1e) captured EGFP efficiently.

Importantly, cargo release is decoupled from condensate integrity: increasing ionic strength or shifting pH returned EGFP to the dilute phase while the condensate scaffold remained intact by confocal microscopy (Fig. 1h), and the released EGFP retained fluorescence (Fig. 1h). This behaviour is consistent with orthogonal interaction control, in which electrostatic contacts dominate cargo association and are selectively weakened by salt/pH, whereas scaffold cohesion remains comparatively insensitive to electrostatic screening, consistent with a major contribution from aromatic-mediated cohesion (π–π and cation–π), enabling reversible cargo capture and release without condensate disassembly.

Because the scaffold persists during release, carrier recovery becomes a physical separation problem rather than a reassembly step. Following trigger-induced release, low-speed centrifugation pellets the STAND condensates while released cargo remains in the supernatant (Fig. 1h); the pellet can be dissolved in stock buffer again and then resuspended in low-salt buffer to regenerate condensates with high binding capacity. Across repeated capture-release cycles, STAND condensates retained performance, contrasting with many stimulus-responsive coacervate systems in which cargo release is coupled to droplet dissolution or requires bespoke chemical triggers^3–6^.

### Self-condensation enables chromatography-free recovery from crude lysate

A distinct advantage of STANDs is that phase separation provides a built-in all-aqueous enrichment/purification handle that avoids chromatography in our workflow (Fig. 1i). Following expression, crude lysates are simply adjusted to induce droplet formation, driving the miniprotein to self-concentrate into a dense condensate fraction while soluble impurities remain in the supernatant. This condensed phase is then recovered by low-speed centrifugation and tolerates stringently washing (including high-salt and chaotropic buffers) to strip residual contaminants. This process efficiently removes impurities within the lysate pellet (Supplementary Fig. 1), yielding high-purity miniproteins as confirmed by SDS-PAGE (Fig. 1i). The purified protein can be redispersed directly for downstream formulation and delivery experiments (Fig. 1d,e and 4). Besides STAND, other STAND variants can also be purified using this workflow (Fig. 1d,e,i). By obviating the need for labor-intensive, solvent-heavy reverse-phase HPLC, which is a standard requirement for synthetic peptide carriers, this all-aqueous, chromatography-free workflow simplifies production by eliminating chromatographic purification and reduces reliance on organic solvents, while enabling one-step recovery from crude lysates.

To test whether π-associated residues are required for condensation-driven recovery, we generated variants in which all histidines or all tyrosines were replaced by alanines. In contrast to STAND, these variants did not self-enrich into a pelleted condensate fraction and therefore could not be isolated using the condensation-enabled purification workflow (Fig. 1i), consistent with a key role for histidine/tyrosine-mediated π interactions (Fig. 1b,c) in establishing a recoverable condensed scaffold.

### STAND condensates withstand physicochemical extremes with tunable cargo partitioning

Fluorescence recovery after photobleaching (FRAP) of EGFP within EGFP-loaded STAND droplets showed partial fluorescence recovery (∼30–40% over 2 min; Fig. 3a,b), indicating measurable cargo mobility within the condensate on this timescale, while a slower/immobile fraction persists. Time-lapse imaging revealed droplet fusion for both STAND and EGFP-loaded STAND condensates (Figs. 2c and 3c), supporting a liquid-like condensate state. These results demonstrated that both STAND and cargo-loaded STAND undergo liquid-liquid phase separation (LLPS) while maintaining stable binding with the cargo. We therefore asked whether this condensate state can coexist with extreme physicochemical conditions and sustain cargo recruitment by systematically challenging STAND condensates across harsh solution conditions.

**Fig. 2:**
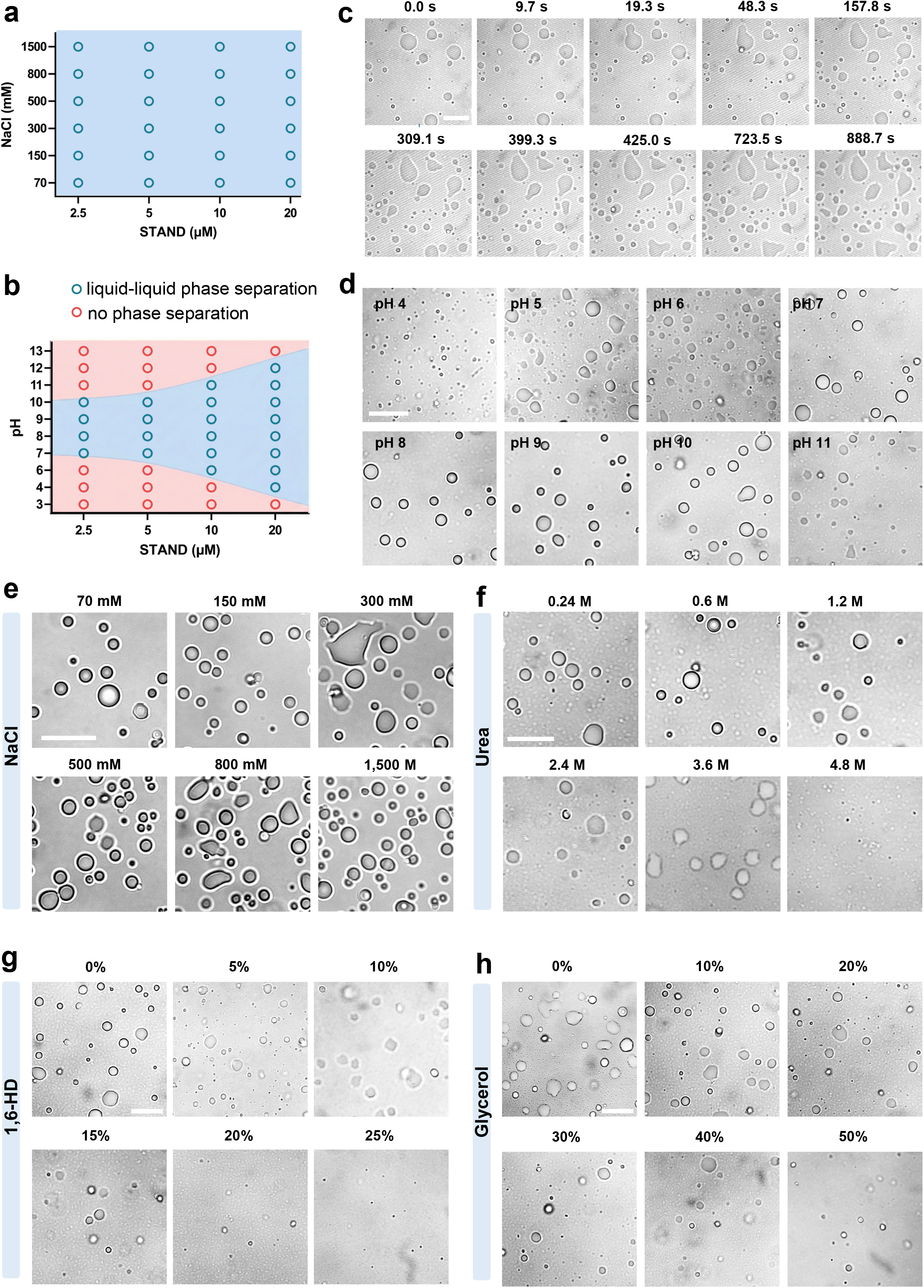
STAND condensates occupy an expanded physicochemical operating window. **a,b,** Phase behaviour of STAND mapped across ionic strength and pH (phase diagrams). **c,** Time-lapse bright-field images showing fusion and relaxation of STAND droplets, consistent with a liquid-like condensate state. **d–h,** Representative bright-field images of STAND (50 µM) condensates formed in vitro under varied conditions: pH (d), NaCl (e), urea (f), 1,6-hexanediol (g) and glycerol (h). Scale bars, 10 µm.

**Fig. 3:**
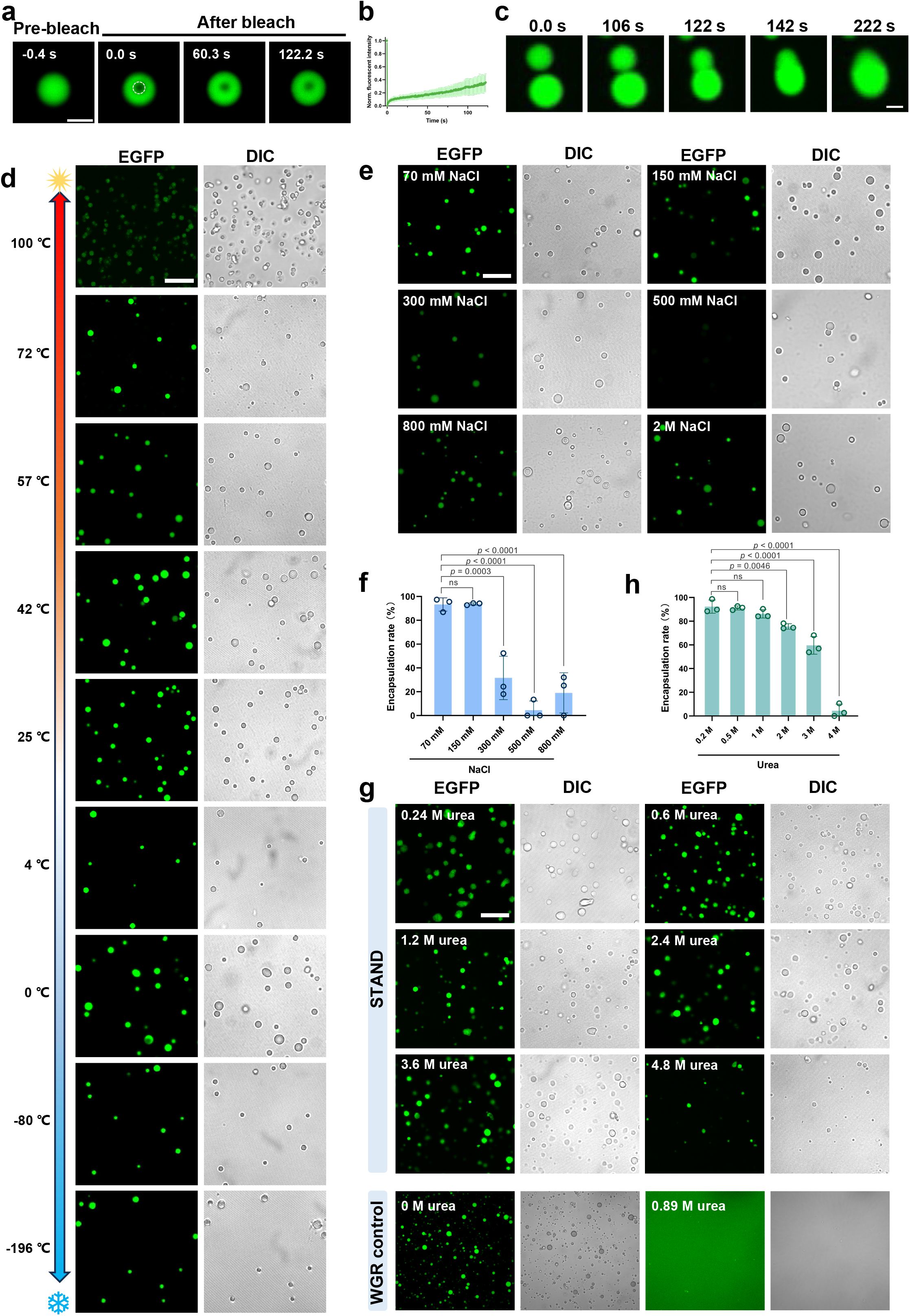
Cargo-loaded STAND condensates retain liquid-like dynamics and reversible cargo partitioning under extreme conditions. **a,** Representative FRAP images of an EGFP-loaded STAND focus before and after photobleaching. **b,** FRAP recovery curves for EGFP in STAND condensates (n = 18 condensates; mean ± s.d.). **c,** Time-lapse images showing fusion of two EGFP-loaded STAND droplets. **d,** Fluorescence and bright-field images of EGFP (5 µM)-loaded STAND (50 µM) condensates following temperature challenges spanning cryogenic to boiling water exposure and cooling to imaging temperature. **e,g,** Representative images of EGFP (5 µM)-loaded STAND (50 µM) or WGR control (2.1 mM) condensates in 10 mM potassium phosphate buffer (pH 7.5) containing the indicated NaCl (e) or urea (g) concentrations. **f,h,** EGFP encapsulation efficiency as a function of NaCl (f) or urea (h), quantified from EGFP fluorescence remaining in the supernatant after centrifugation (mean± s.d,; one-way ANOVA; ns, not significant). Scale bars, 1 µm (a); 2 µm (c); 10 µm (d,e,g).

#### Salt

Unlike most reported condensates, which dissolve or age under moderate ionic strength ^16, 17, 19, 20, 27^, STAND droplets remain phase-separated across an exceptionally broad NaCl window. Droplets persist up to at least 1.5-2.0 M NaCl (Figs. 2a,e and 3e) while retaining morphology comparable to that observed at low salt (Fig. 2e). Notably, condensates still form at STAND concentrations as low as 2.5 µM in buffers containing 70-1,500 mM NaCl (Fig. 2a), indicating that the cohesion network stabilizing the condensed phase is robust to electrostatic screening.

To quantify how salt modulates cargo partitioning, we measured EGFP encapsulation. At low ionic strength, EGFP is sequestered nearly quantitatively into the condensate phase, and high loading is maintained up to 150 mM NaCl (Fig. 3f). Increasing NaCl to 500 mM releases most cargo while droplets remain intact (Fig. 3e,f), directly demonstrating the designed orthogonality: electrostatic charge–charge interactions govern cargo association and can be selectively weakened by salt without disrupting the π-mediated condensate scaffold. At still higher ionic strength (800–2,000 mM NaCl), cargo loading shows a modest re-entrant increase (Fig. 3e,f), suggesting that additional salt-dependent interactions can contribute under these extreme conditions while condensate integrity is maintained.

#### pH

Across pH 4-11, STAND remains phase-separated as assessed by turbidity (20 µM) and microscopy (50 µM), with broadly similar droplet morphology across this window (Fig. 2b,d). This concentration is around 10-fold lower than other peptide coacervates, which are normally used in the mM range^3, 4, 6, 31^. As expected for LLPS, lowering STAND concentration narrows the pH window of phase separation, whereas higher concentrations broaden it (Fig. 2b), indicating that the effective interactions remain robust over large changes in protonation state.

#### Urea

Whereas many protein and peptide condensates are readily disrupted by chaotropes^32, 33^, STANDs exhibit a strikingly higher tolerance to urea. At 50 µM, STANDs remain phase-separated across a broad urea range of 0.24–4.8 M (Fig. 2f). Only at the highest urea concentration tested (4.8 M) did droplets become smaller and partly dissolved (Fig. 2f and 3g), indicating strong resistance to chaotropic stress. Consistent with this robustness, EGFP encapsulation remains high in 0.24–2 M urea and is still substantial at 3 M urea (∼60%; Fig. 3g,h). Even above 4 M urea, STAND droplets remain detectable and continue to recruit EGFP (Fig. 3g). In sharp contrast, control WGR condensates, despite being tested at a 42-fold higher peptide concentration, lose their condensate morphology even in the presence of only 0.89 M urea (Fig. 3g). Together, these results highlight a dramatic difference between conventional peptide condensates and STANDs: STANDs maintain both droplet integrity and cargo recruitment under chaotropic conditions that readily dissolve normal condensates.

#### 1,6-hexanediol (1,6-HD) and glycerol

1,6**-**HD is a typical reagent used to disrupt hydrophobic and π-π interactions within condensates. While 5%-10% (v/v) 1,6-HD is enough to disassemble protein condensates^34, 35^, STAND condensates remain detectable even at 15-25% (v/v) 1,6-HD (Fig. 2g). Additionally, high concentration of glycerol (40-50%, v/v) can modestly reduce droplet formation propensity of STANDs (Fig. 2h). In both cases, cargo recruitment is preserved whenever droplets are present (Extended Data Fig. 1), indicating that cosolvent perturbations modulate condensate abundance/size more strongly than cargo partitioning.

Together, these results place STANDs in a region of phase space where a single miniprotein condensate remains phase-separated and cargo-competent across salt, chaotrope and pH extremes that typically destabilize peptide condensates. Having established that cargo-loaded STAND condensates remain stable and reversibly addressable across harsh solution conditions in vitro, we next tested whether these assemblies act as efficient intracellular delivery vehicles in mammalian cells.

### STAND condensates deliver protein cargo across cells and spinal cord tissue

We first assessed cytotoxicity under the conditions used for delivery. STAND treatment did not measurably reduce cell viability of HEK293T, H1299 and HeLa cells under the tested dose and incubation regime, indicating excellent biocompatibility (Fig.4a). Next, we assessed the breadth of STAND-mediated delivery across multiple cell types and environmental conditions. We applied cargo-loaded STANDs to a diverse panel of mammalian cells, including HEK293T cells (Fig.4e-i), H1299, B16-F10 cells (Fig.4b), HeLa cells (Extended Data Fig. 2a), H1 stem cells, and mouse primary lung fibroblasts (Fig. 4c,d). In all these cell types, we observed intracellular fluorescence with a predominantly diffuse distribution by confocal microscopy, indicating effective cytoplasmic delivery of different protein cargoes, including EGFP (Fig. 4b,c), IgG antibody (Fig. 4e,f), TRIM21, and HNRNPU (Fig. 4g-i). These results show that STANDs can mediate efficient intracellular delivery across multiple cargos and cell types.

**Fig. 4:**
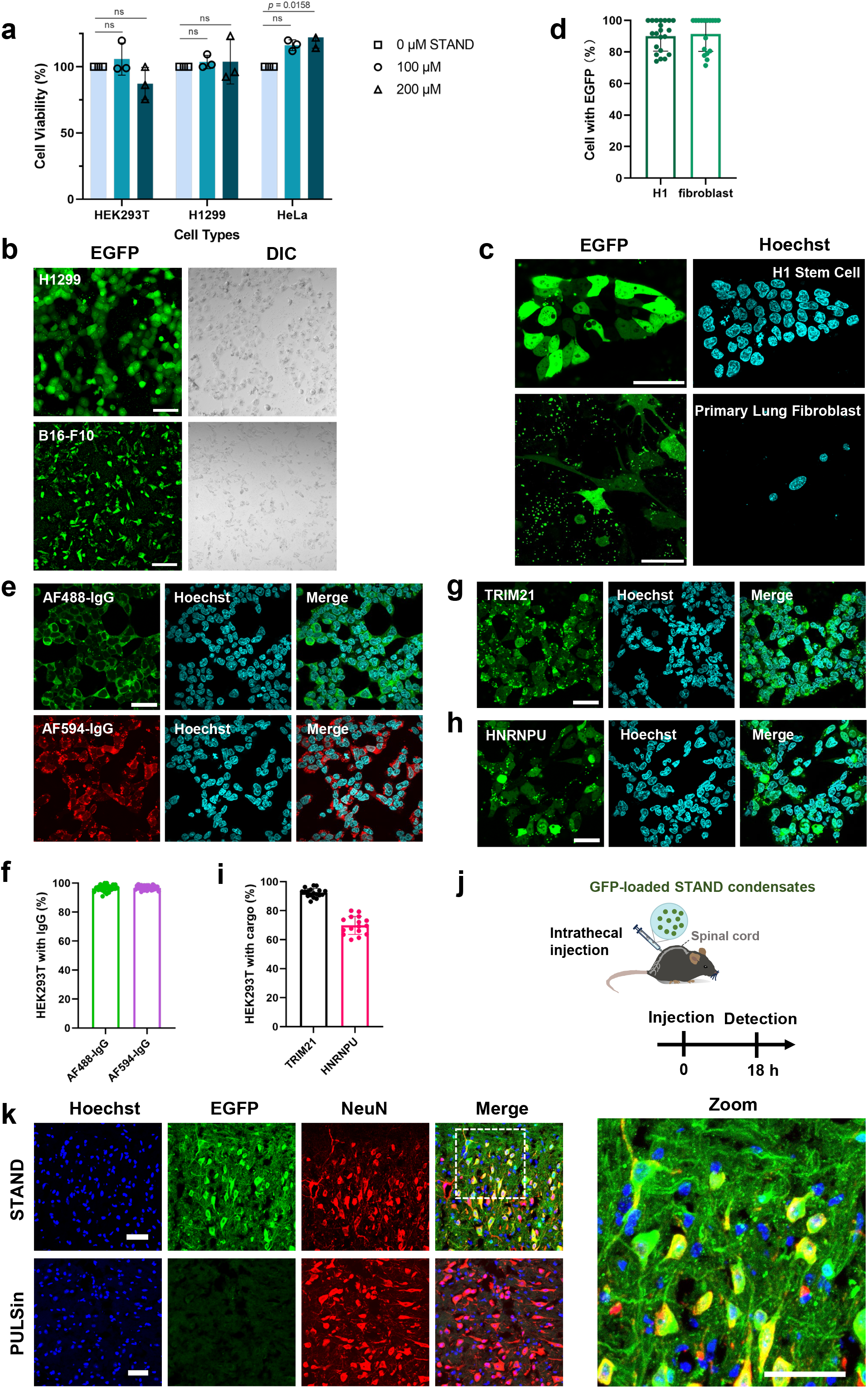
STAND condensates enable broad cytosolic delivery of diverse protein cargoes across mammalian cell types and spinal cord tissue. **a,** Cell viability assessed by CCK-8 after 4 h treatment of HEK293T, H1299 or HeLa cells with STAND, followed by 20 h culture (mean ± s.d.; wo-way ANOVA with Tukey’s multiple comparisons test; ns, not significant). **b,c,** Representative confocal fluorescence images showing cytosolic EGFP signal after 4 h incubation with EGFP (5 µM)-loaded STAND (50 µM) in H1299 (b, top), B16-F10 (b, bottom), H1 stem cells (c, top) and primary lung fibroblasts (c, bottom). **d,** Quantification of EGFP-positive cells for the experiments shown in c. **e,f,** Representative confocal fluorescence images (e) and quantification (f) of HEK293T cells treated for 4 h with 50 µM STAND loaded with AF488-IgG and AF594-IgG. **g–i,** Representative confocal fluorescence images (g,h) and quantification (i) of HEK293T cells treated for 4 h with 50 µM STAND loaded with TRIM21 (g) or HNRNPU (h). **j,** Schematic of intrathecal administration of EGFP (1 mM)-loaded STAND (500 µM) condensates and the in vivo detection timeline (imaging at 18 h post-injection). **k,** Representative confocal fluorescence images of spinal cord tissue 18 h after injection showing EGFP signal (green); nuclei are counterstained with Hoechst (blue). Boxed region is shown at higher magnification (right). Scale bars, 100 µm (b); 50 µm (c); 40 µm (e,g,h); 50 µm (k).

To test whether STAND condensates retain delivery competence in vivo, beyond cell culture, we performed intrathecal administration of an EGFP-loaded formulation (10 µL, 25 µM EGFP with 500 µM STAND) into C57BL/6 mice (Fig. 4j). At 18 h post-injection, confocal imaging of the spinal cord sections revealed robust intracellular EGFP fluorescence within the tissue. Crucially, higher-magnification views revealed extensive colocalization of the delivered EGFP with NeuN, confirming successful and direct intracellular protein delivery into mature spinal cord neurons (Fig. 4k and Extended Data Fig. 2b). This in vivo proof-of-concept extends the orthogonality-programmed condensate carrier to a physiologically demanding CNS tissue context, demonstrating that STAND condensates can efficiently navigate complex tissue microenvironments to deliver protein cargo into primary neurons following intrathecal administration..

### Condensates retain function after heating, freeze–thaw cycling and desiccation

We next examined whether STAND formulations withstand harsh processing stresses while retaining condensate formation, cargo sequestration and delivery function.

#### Elevated temperatures

To test thermal robustness with cargo present, STAND–EGFP formulations were challenged by extreme temperatures from -196 °C (liquid nitrogen) to 100 °C (boiling water). We found that the droplets remained observable and enriched in EGFP (Fig. 3d). STANDs also remained condensed after heating to at least ∼100-105 °C, demonstrating that the miniprotein condensate itself withstands boiling-type temperatures and re-establishes a condensed phase upon cooling (Fig. 3d). These heated (at 57 °C or 72 °C) STAND-EGFP protein formulations produced intracellular EGFP fluorescence in HEK293T and H1299 cells comparable to non-heated controls (Fig. 5a-c and Extended Data Fig. 3a,b). Notably, benchmarking against the commercial protein delivery reagent PULSin showed ∼2 - fold higher delivery for STAND at 25 °C (86 ± 3% versus 42 ± 5% EGFP-positive cells; Fig. 5d,e). After 72 °C pre-heating, STAND retained high delivery efficiency (∼85 ± 4%), whereas PULSin performance was markedly reduced (∼17 ± 5%; Fig. 5d,e).

**Fig. 5:**
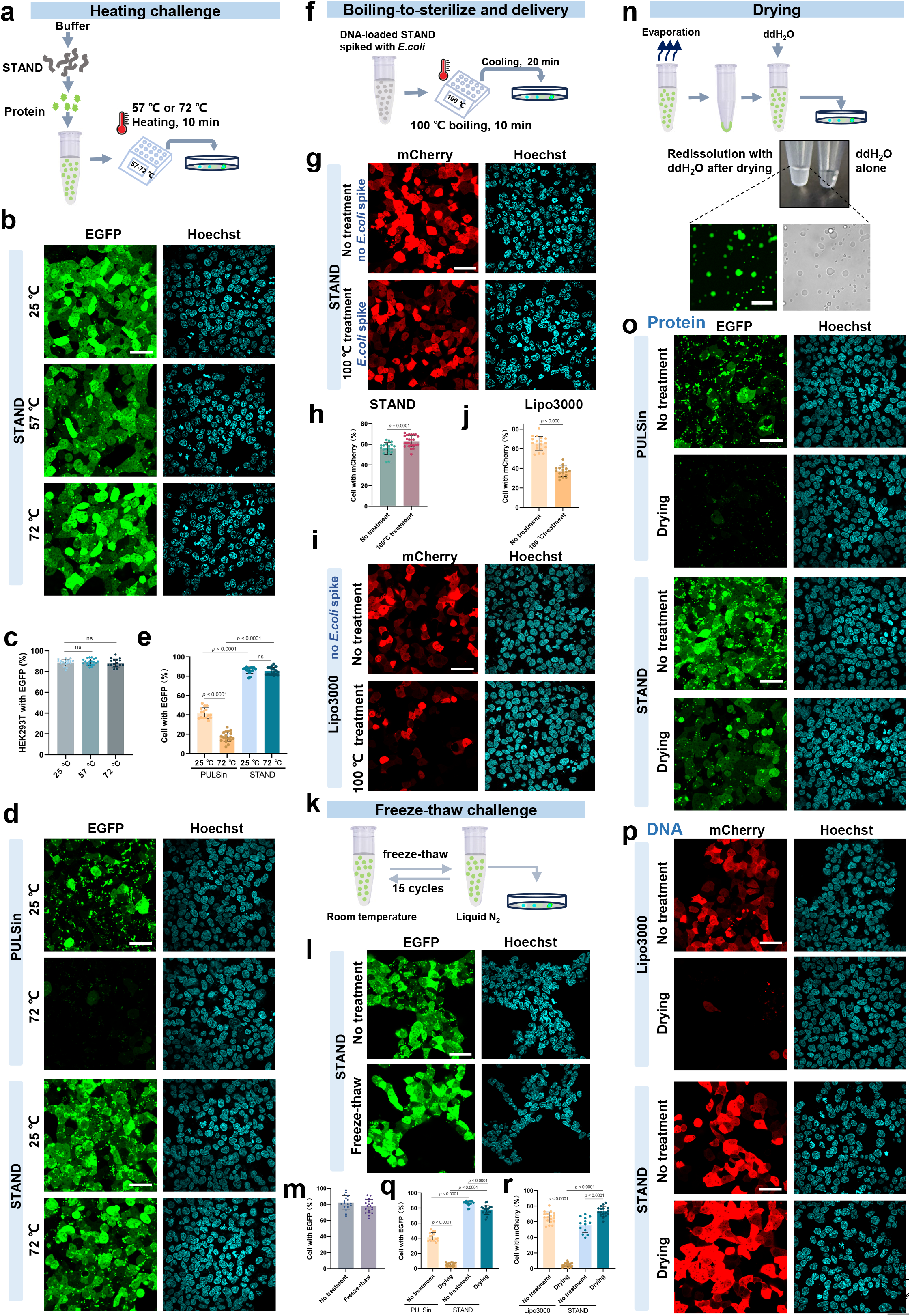
Process-resilient delivery enables boiling sterilization-, heat- and drying-compatible workflows. **a,** Schematic of intracellular cargo delivery after thermal treatment of cargo-loaded STAND condensates. **b,c,** Representative confocal fluorescence images (b) and quantification (c) of EGFP-positive HEK293T cells after 4 h incubation with EGFP (5 µM)-loaded STAND (50 µM) heated at 57 °C or 72 °C for 10 min prior to delivery. **d,e,** Benchmarking heat tolerance against a commercial protein delivery reagent (PULSin): representative confocal images (d) and quantification (e) of HEK293T cells treated with EGFP (1 µM) formulations delivered by PULSin or STAND (50 µM) after pre-heating at 25 °C or 72 °C for 10 min. **f,** Schematic of the boil-to-sterilize-and-deliver workflow. The STAND-DNA mixture was deliberately spiked with live *E. coli* BL21 (DE3) (2.1 × 10^5^ CFU). **g,h,** DNA delivery by 100 µM STAND following the boil-to-sterilize-and-deliver workflow in (f). Representative confocal images (g) and quantification (h) of HEK293T cells transfected with STAND-DNA (mCherry, 500 ng) formulations with or without boiling (100 °C, 10 min). **i,j** Representative confocal images (i) and quantification (j) of HEK293T cells transfected with Lipofectamine 3000-DNA (mCherry, 300 ng) formulations with or without boiling (100 °C, 10 min). Bacteria are not spiked in this group. **k,** Schematic of delivery after repeated freeze-thaw cycling. **l,m** Representative confocal fluorescence images (l) and quantification (m) showing that 15 freeze–thaw cycles do not measurably reduce EGFP delivery efficiency. **n,** Schematic of delivery after air-drying and redissolution; photographs show condensate appearance after reconstitution and confocal fluorescence images show EGFP recruitment after re-formation of condensates. **o,q,** Benchmarking drying tolerance against a commercial protein delivery reagent PULSin. Representative confocal fluorescence images (o) and quantification (q) of HEK293T cells treated with fresh versus dried-and-reconstituted STAND-EGFP protein or PULSin-EGFP protein complexes. The reconstituted complexes after desiccation retained >80% uptake efficiency. **p,r,** Benchmarking drying tolerance against a commercial DNA delivery reagent Lipofectamine 3000. Representative confocal fluorescence images (p) and quantification (r) of HEK293T cells treated with fresh versus dried-and-reconstituted STAND-DNA (mcherry, 300 ng) or Lipofectamine 3000-DNA (mcherry, 300 ng) complexes. Statistics in c, e, h, j, m, q and r were analyzed using a two-tailed unpaired t-test (ns, not significant). Data are presented as mean± s.d. Scale bars, 40 µm (b,d,g,i,l,o,p); 10 µm (n).

#### Freeze–thaw and cryogenic storage

STANDs loaded with protein cargo were frozen in liquid nitrogen and thawed repeatedly. After freeze-thaw cycles, droplets re-formed with similar size and morphology, and cargo enrichment (Fig. 3d). When applied to HEK293T cells, formulations subjected to 15 freeze–thaw cycles delivered protein cargo as efficiently as freshly prepared samples (Fig. 5k-m), indicating that neither the condensate state nor delivery function is compromised by repeated freeze–thaw.

#### Drying and rehydration

To test dehydration tolerance, STAND-cargo formulations were air-dried and subsequently rehydrated. Upon rehydration, droplets re-formed with similar morphology, and continued to sequester EGFP protein cargo (Fig. 5n). Protein delivery by STAND remained high after drying/rehydration (EGFP-positive cells: 86 ± 3% fresh versus 78 ± 6% reconstituted; Fig. 5o,q), whereas the commercial reagent PULSin was virtually rendered inactive under the same treatment (42 ± 5% to 5 ± 2%; Fig. 5o,q).

For nucleic acid cargo, dried/rehydrated STAND-DNA (mCherry) formulations likewise maintained high transfection (73 ± 6% mCherry-positive cells; Fig. 5p,r), while Lipofectamine 3000–DNA controls were strongly impaired by drying (65 ± 7% to 5 ± 3%; Fig. 5p,r).

Collectively, these experiments show that STAND formulations are exceptionally robust to freezing, heating and drying, with delivery function preserved under conditions that typically destroy conventional peptide condensates and many commercial delivery reagents.

### Boiling sterilizes condensates without compromising cargo delivery

We next asked whether STAND formulations could be sterilized by boiling without compromising DNA delivery competence. STAND condensates were mixed with plasmid DNA and either left uncontaminated or deliberately spiked with a suspension of live bacteria. Matched aliquots were then either kept at room temperature (unheated controls) or heated to 100 °C for 10 min and cooled to 37 °C before being applied directly to mammalian cells (Fig. 5f).

Boiling eliminated culturable bacteria in our contamination assay (Extended Data Fig. 3c) and prevented bacterial overgrowth in mammalian cultures: unheated STAND-DNA formulations spiked with bacteria rapidly contaminated the culture and caused widespread loss of viable cells, whereas boiled formulations introduced no detectable contamination (Extended Data Fig. 3c,d). Importantly, this sterilization step did not abrogate STAND function—after cooling, the boiled formulations still supported DNA delivery, as evidenced by plasmid-encoded mCherry expression and the fraction of mCherry-positive cells (Fig. 5g,h). In contrast, boiling severely impaired transfection mediated by Lipofectamine 3000 (65 ± 7% to 37 ± 5% mCherry-positive cells; Fig. 5i,j), underscoring the unusual process tolerance of the STAND carrier. Consistent with a persistent carrier scaffold, droplets remain detectable after boiling treatment and subsequent cooling (Fig. 3d).

Together, these results establish a practical one-pot boil-to-sterilize-and-deliver workflow: crude, non-sterile STAND-DNA preparations can be heat-sterilized and then used directly for transfection.

### Charge density, rather than sequence patterning, governs condensate delivery

To uncover the design rules governing STAND condensation and delivery, we constructed a panel of representative sequence variants that systematically rewire charge content and distribution while preserving the overall scaffold-forming composition (Fig. 6a and Supplementary Table 1).

**Fig. 6.**
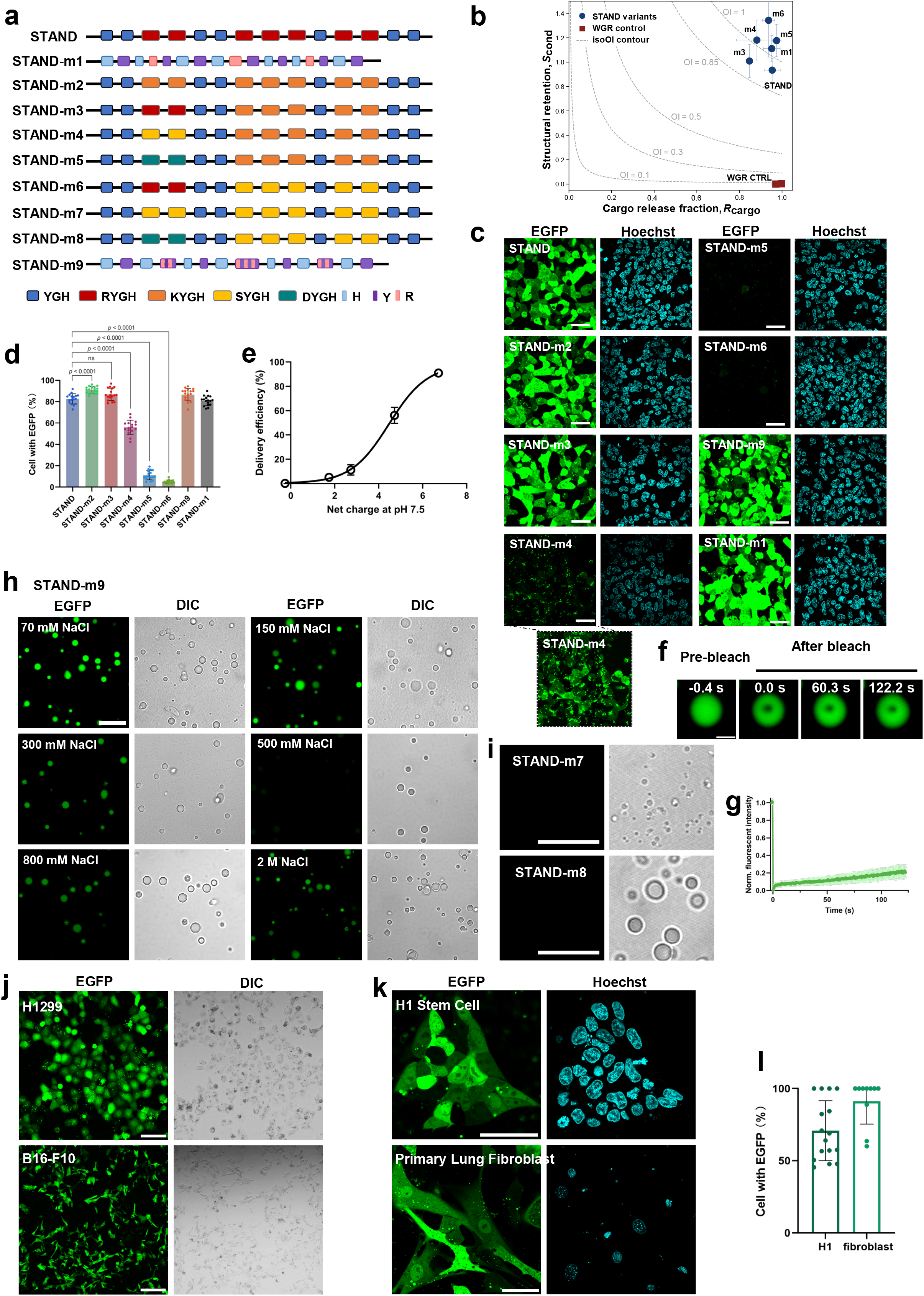
Composition-encoded grammar governs cargo coupling and delivery. **a,** Schematic architectures of STAND variants. **b**, Release–retention map separating orthogonal STAND condensates from the release-coupled WGR control. Cargo release fraction, R_cargo_, was quantified either from cargo fluorescence recovered in the dilute phase after trigger application or from the loss of droplet-associated EGFP signal in confocal images. Structural retention, S_cond_, was quantified independently of cargo fluorescence from bright-field condensate area or OD600-based turbidity measurements. Grey dashed lines indicate iso-orthogonality contours defined as OI=(R_cargo_×S_cond_)^0.5^. Data are shown as mean ± s.e.m. **c,d,** Representative confocal fluorescence images (b) and quantification (c) of HEK293T intracellular 5 µM EGFP delivery efficiency for 50 µM STAND variants. For statistical analysis, an ordinary one-way ANOVA with multiple comparisons test was performed (ns, not significant). Data are shown as mean± s.d. **e,** Correlation between delivery efficiency and calculated net charge at pH 7.5. **f,g,** FRAP analysis of EGFP-loaded STAND-m9 condensates: representative images before/after photobleaching (e) and recovery curves (f) (n = 14 condensates; mean ± s.d.). **h,** Representative confocal fluorescence images of EGFP (5 µM)-loaded STAND-m9 (50 µM) condensates in 10 mM potassium phosphate buffer (pH 7.5) across NaCl concentrations. **i,** Representative confocal fluorescence images of 5 µM EGFP recruitment of 50 µM STAND-m7/m8 condensates in 10 mM potassium phosphate buffer (pH 7.5) with 70 mM NaCl. **j,k,** Representative confocal fluorescence images showing cytosolic EGFP after treatment with STAND-m9 (50 µM, 4 h) in H1299 and B16-F10 cells (i), and in H1 stem cells and primary lung fibroblasts (j). **l,** Quantification of EGFP-positive H1 cells and primary fibroblasts from j. Scale bars, 40 µm (c); 1 µm (f); 10 µm (h,i); 100 µm (j); 50 µm (k).

#### Orthogonality benchmark

We first asked whether charge-tuned STAND variants retain the materials behaviour that distinguishes STAND from release-coupled condensate carriers. To visualize this property, we mapped each condensate in a release–retention space defined by cargo release fraction, R_cargo_, and structural retention, S_cond_. We defined an orthogonality index OI=(R_cargo_×S_cond_)^0.5^. In conventional condensate-like carriers, cargo unloading can be inseparable from carrier dissolution, because the same interaction network often mediates both cargo retention and phase stability. The WGR control carrier exemplified this coupled regime: it released cargo efficiently but showed near-complete loss of structural retention. By contrast, representative STAND variants clustered in a distinct high-release and high-retention region of the release–retention map (Fig. 6b). Thus, STAND variants do not merely improve either release or stability alone; they escape the release–dissolution trade-off by preserving cargo–structure orthogonality across charge-rewired scaffolds.

#### Charge density

Condensation tolerates large changes in net charge. Across a charge series spanning strongly cationic STAND variants (m1, m2, m3, m9), weakly cationic variants (m4–m6), a nominally neutral variant (m7) and an anionic variant (m8) at pH 7.5, all sequences remained capable of forming condensates (Extended Data Figs. 4-6). The persistence of phase separation despite large shifts in net charge indicates that charge–charge electrostatics are not the dominant driver of condensation in this system, consistent with a scaffold stabilized primarily by π-mediated cohesion.

In contrast, charge density gates cargo coupling and delivery. Highly cationic variants (STAND, STAND-m2 and STAND-m3; +6.72–6.74 at pH 7.5) supported efficient delivery into mammalian cells (Fig. 6c and Supplementary Fig. 2). Reducing net charge to +4.72 (STAND-m4) decreased delivery efficiency to ∼60% of STAND (Fig. 6c,d). Further reductions in cationic density (≤+2.73; STAND-m5 and STAND-m6) did not prevent condensate formation (Extended Data Fig. 6) but markedly reduced the amount of protein delivered per cell (Fig. 6c,d), consistent with weaker electrostatic coupling to typically anionic protein and nucleic-acid surfaces (Fig. 6e and Extended Data Fig. 7). Neutralizing cationic residues further (STAND-m7) diminished delivery, and the anionic variant (STAND-m8) showed markedly reduced (near-undetectable) EGFP recruitment under low-salt conditions (Fig. 6i). This indicates that electrostatics, rather than the aromatic scaffold, is the dominant tunable variable for cargo coupling and delivery.

To exclude the possibility that reduced delivery arises from a transition to an arrested/solid condensate state, we performed EGFP FRAP across the variant panel. All variants showed persistent partial recovery (Fig. 6f,g and Extended Data Fig. 9), indicating that cargo retains measurable mobility within droplets. Together, these results argue that the delivery differences primarily reflect changes in cargo coupling and cellular engagement, rather than solidification of the condensate phase.

To further separate cargo recruitment from cellular entry, we tested an anionic STAND variant (STAND-m8) loaded with a strongly cationic GFP(+36) cargo. Although STAND-m8 efficiently enriched GFP(+36), it did not mediate efficient cellular delivery (Extended Data Fig. 8a,b), indicating that net cationic character of the condensate scaffold itself—not only cargo partitioning—is required for productive uptake. This requirement is consistent with the predominantly anionic character of the mammalian cell surface, arising from the glycocalyx and anionic phospholipids^36^.

#### Charge tuned delivery at acidic pH

STANDs remain stable across a wide pH range and maintain strong yet dynamic associations with cargo (Extended Data Fig. 9). This remarkable property is highly advantageous for application in acidic biological environments, such as mucosal surfaces or tumour microenvironments. To explore this translation potential, we further tested the capability of STANDs to deliver protein cargo into mammalian cells under acidic conditions. We decreased the system pH to acidic conditions (pH=5.45), where STAND-m7 and STAND-m8 become positively charged and EGFP is negatively charged. STAND-protein condensates remained stable, and when applied to cells in 10 mM potassium phosphate buffer (pH 4), still mediated protein uptake (Extended Data Fig. 8c). Thus, STANDs are functional not only at neutral but also acidic pH values that would compromise many conventional delivery reagents.

#### Sequence pattern

One important question is whether sequence pattern is required for the delivery effect. Strikingly, when we kept the H, Y, and R numbers consistent, and scrambled the residue order of STAND to STAND-m1, in which all positively charged residues and hydrophobic residues were clustered together, the peptides still formed condensates, bound cargo and delivered proteins into cells with efficiencies comparable to the original STAND sequence (Fig. 6c,d, and Extended Data Figs. 4,7 and 9). This suggested that sequence pattern is not strictly required unlike in other peptide condensates^3, 4, 7, 14, 22, 31, 37–39^. To verify this, we further scrambled the sequence to make a STAND-m9, containing a charge and hydrophobic pattern different from STAND or STAND-m1. We found that it still formed condensates, bound cargo and delivered proteins into cells with efficiencies comparable to the original STAND sequences (Fig. 6c,d,f-h,j-l). These data demonstrate that within the tested sequence space, net cationic density is a strong predictor of cargo coupling/delivery, while residue order is not strictly required.

### A non-canonical endocytic route mediates STAND uptake

Finally, we sought to define the endocytic route by which STANDs enter cells. We profiled EGFP delivery in the presence of pharmacological inhibitors that target distinct endocytic mechanisms.

Delivery was strongly temperature-dependent: lowering incubation temperature to 4 °C strongly reduced intracellular EGFP fluorescence (Extended Data Fig.10c,d), demonstrating that STAND uptake is an active, energy-dependent process rather than passive membrane permeation. Uptake was markedly reduced by actin disruption (cytochalasin D) and PI3K inhibition (wortmannin) (Extended Data Fig. 10a,b), but was insensitive to inhibitors of clathrin (chlorpromazine), caveolae (MβCD), or macropinocytosis (EIPA) (Extended Data Fig.10a,b,e,f). Similarly, ML141, targeting a Cdc42-associated route, had no appreciable effect (Extended Data Fig. 10e,f).

Thus, these data show that STAND entry is actin- and PI3K-dependent but clathrin-, caveolae-, raft- and EIPA-insensitive. This inhibitor profile is incompatible with classical clathrin-mediated endocytosis and with canonical, EIPA-sensitive macropinocytosis. Instead, inhibitor sensitivities are consistent with an atypical clathrin-independent endocytic route that relies on actin remodelling and PI3K activity but bypasses some of the key regulators of standard macropinocytic pathways (Extended Data Fig. 10g). Crucially, our results demonstrate that STANDs are mechanistically distinct from previously reported EIPA-sensitive peptide coacervates^7, 40^, establishing that extreme material robustness is fully compatible with efficient, non-canonical cellular uptake.

### Outlook

We report STAND condensates, a rationally designed family of miniprotein condensates that resolves a central, widely accepted limitation in programmable soft materials: the fundamental trade-off between structural persistence and functional cargo exchange. By segregating condensate cohesion and cargo binding into distinct non-covalent modules, our system operationally decouples scaffold integrity from cargo handling. An aromatic-rich scaffold remains recoverable under conditions that strongly screen electrostatic interactions, whereas cargo partitioning remains independently tunable, which is unachievable by current reported condensates^4–6, 8, 27, 38, 41–43^.

This orthogonal architecture expands protein condensates from transient carriers into reprocessable biomolecular materials and enables workflows previously impractical for condensate carriers^4, 6, 7, 27, 44, 45^. Rather than acting as fragile, sacrificial assemblies, STAND retains phase separation and biological activity after extreme handling stresses, including boiling, repeated freeze–thaw cycling, and dehydration–rehydration. STAND represents the first reported protein condensate enabling all-aqueous, chromatography-free purification directly from crude lysates, which could reshape biomanufacturing workflows, potentially eliminating HPLC-intensive steps that currently limit scalability of protein coacervate production^3–5, 27, 42, 43, 45, 46^. STAND’s tolerance to boiling further enables a simple boil-to-sterilize-and-deliver route that preserves high transfection efficiency—demonstrating broad delivery across multiple cell types and neuron in the spinal cord—even when standard commercial reagents are ineffective. This opens opportunities for simplified sterilization workflows in therapeutic delivery. Future applications could exploit this property for point-of-care formulations or resource-limited settings where cold-chain requirements currently limit access.

Our sequence and perturbation analyses reveal that STAND operates through a composition-encoded design grammar rather than requiring uniquely privileged sequence patterns as other peptide condensates demand ^3, 4, 7, 14, 31, 37–39^. By defining aromatic and cationic contributions as partially independent levers, this framework shifts condensate engineering away from uniquely privileged sequence patterns toward the rational balancing of modular interaction classes.

More broadly, these findings expand the accessible operational phase space of biomolecular condensates towards manufacturing- and deployment-relevant conditions. STAND provides a foundational example of a recoverable, chemically programmable condensate that remains functional under real-world processing constraints. The orthogonality-guided design principles established here should inform the development of reusable capture materials, intracellular delivery systems, artificial membraneless organelles and other synthetic-biology modules. Ultimately, this strategy offers a transferable blueprint for engineering other soft-matter systems in which physical robustness and dynamic function have traditionally been treated as mutually exclusive.

## Methods

### Materials

Unless otherwise stated, reagents were purchased from commercial suppliers and used as received. Protein purification resins were from Cytiva. Endocytosis inhibitors and related reagents included: 5-(N-ethyl-N-isopropyl) amiloride (EIPA; Beijing Hwrkchemical), wortmannin (Beijing Psaitong Biotechnology), cytochalasin D (Shanghai Yien Chemical Technology), chlorpromazine (Shanghai Yuanye Bio-Technology), ML141 (Jiangsu Aikon), and methyl-β-cyclodextrin (MβCD; Shanghai Macklin). IPTG was from Shanghai Dibai Biotechnology and TCEP·HCl was from Shanghai Aladdin Biochemical Technology. Glycerol and 1,6-hexanediol (1,6-HD) were from Shanghai Hushi. Cell culture reagents included DMEM, RPMI-1640, PBS, and penicillin–streptomycin (100×) (Hangzhou Baobio Biotechnology); Opti-MEM (Gibco); and FBS (BIOVISTECH). The CCK-8 kit was from Biosharp. Alexa Fluor 488- or 594-labelled IgG (AF488/AF594-IgG) was from Invitrogen. Lipofectamine 3000 (Lipo3000) was purchased from Thermo Fisher Scientific (Waltham, MA, USA). PULSin was purchased from Polyplus Transfection (Illkirch, France). ROX-modified RNA was synthesized by GenScript. HEK293T, H1299, HeLa cell lines were obtained from ATCC and the H1 cell line was kindly provided by Professor Wensheng Zhang (Jiangsu University).

### Cell culture and animal studies

HEK293T, H1299, and HeLa cells, as well as mouse primary lung fibroblasts, were cultured in DMEM supplemented with 10% FBS, 100 U/mL penicillin, and 100 µg/mL streptomycin. Mouse B16-F10 cells were cultured in RPMI-1640 with 10% FBS, 100 U/mL penicillin, and 100 µg/mL streptomycin. H1 stem cells were cultured in E8 medium. All cells were maintained at 37 °C in a humidified incubator containing 5% CO_2_ and passaged every 2-3 days.

All animal studies were conducted in accordance with the guidance of the Institutional Animal Care and Use Committee at Zhejiang University (ZJU20251128). C57BL/6 female mice (6–8 weeks old) were purchased from Hangzhou Medical College (Zhejiang, China).

### Protein expression and purification

Proteins were expressed in *E. coli* BL21 (DE3). Cultures were grown in LB at 37 °C to mid-log phase and induced with IPTG as described below. Cells were harvested by centrifugation and lysed in the indicated buffers at 4 °C. Clarified lysates were obtained by high-speed centrifugation and purified as described for each protein. BL21 (DE3) cells carrying STAND (or variant) expression plasmids were grown in 1 L LB to OD_600_ = 0.8–1.0 and induced with 1 mM IPTG for 5–8 h at 37 °C. Cells were harvested (4,500g, 30 min) and lysed in ice-cold lysis buffer (50 mM potassium phosphate, pH 7.5, 50 mM NaCl) freshly supplemented with DNase, RNase, and PMSF. Lysates were centrifuged (32,000 rpm, 30 min, 4 °C), and the pellet was washed twice by resuspension in 6 M urea followed by centrifugation to remove soluble contaminants.

Washed pellets were extracted with 2 M guanidine hydrochloride (GdmCl) and centrifuged; the supernatant was incubated on ice until phase separation occurred (transparent-to-turbid transition). Phase-separated material was collected by centrifugation (15,000 rpm, 15 min, 4 °C) and dissolved in about 40 µL lysis buffer containing 8 M urea. Protein concentration and A260/A280 were assessed by NanoDrop. When nucleic-acid contamination was detected (unsatisfactory A260/A280), the sample was diluted into ddH_2_O containing ∼500 mM NaCl to re-induce phase separation and incubated on ice for ≥30 min, followed by centrifugation and resolubilization in lysis buffer containing 8 M urea. This salt-assisted phase separation cycle was repeated as needed. The final pellet was washed once with ddH_2_O to minimize salt carryover, resuspended in ∼40 µL lysis buffer containing 8 M urea, and stored at -80 °C or - 20 °C until use.

TRIM21 was expressed in LB supplemented with kanamycin and induced at OD_600_ = 0.6–0.8 with 1 mM IPTG and 20 µM ZnCl_2_. Cultures were incubated for 16–18 h at 18 °C. Cells were lysed in buffer containing 50 mM Tris (pH 8.0), 200 mM NaCl, 10 µM ZnCl_2_, and 1 mM TCEP. The clarified supernatant was purified using Ni^2+^-NTA agarose and eluted with 100 mM imidazole.

HNRNPU was induced with 1 mM IPTG for 16 h at 18 °C. Cells were lysed in 50 mM Tris (pH 7.5), 1 M NaCl, and 1 mM TCEP and clarified by centrifugation (32,000 rpm, 30 min, 4 °C). The supernatant was purified using Ni^2+^-NTA agarose followed by size-exclusion chromatography (Superdex™ 200).

### In vitro phase separation assays and imaging

Phase behaviour of STAND and variants was assessed by microscopy across protein concentration, pH, and NaCl conditions. For NaCl titrations, STANDs were diluted to the indicated concentration in 10 mM potassium phosphate buffer (pH 7.5) containing the specified NaCl concentrations. For pH titrations, samples were diluted in 10 mM potassium phosphate buffer containing 50 mM NaCl and adjusted to the indicated pH values.

For cargo recruitment imaging, EGFP (5 µM) and STAND (50 µM) were premixed and diluted into 10 mM potassium phosphate buffer (pH 7.5) supplemented with the indicated concentrations of NaCl, urea, 1,6-HD, or glycerol. To test temperature dependence, an analogous mixture was prepared in 10 mM potassium phosphate buffer (pH 7.5) containing 150 mM NaCl and incubated for 10 min at the indicated temperatures. For -196 °C treatment, the mixture was subjected to two freeze–thaw cycles in liquid nitrogen instead of incubation. Immediately after treatment, samples were transferred to 35 mm glass-bottom dishes and imaged using an Olympus FV3000 confocal microscope equipped with a 100× oil-immersion objective (Olympus, Japan).

### Fluorescence recovery after photobleaching (FRAP)

EGFP (final concentration 5 µM) and purified miniprotein (final concentration 50 µM) were premixed and incubated at room temperature for 2 min. The mixture was then diluted with 10 mM potassium phosphate buffer containing 50 mM NaCl (pH 7.0; pH 4.0 for STAND-m7 and STAND-m8), and further incubated at room temperature for 10 min. Samples were transferred to 35 mm glass-bottom dishes and imaged using an Olympus FV3000 confocal microscope with a 100× oil-immersion objective. For FRAP, a region of interest was selected and photobleached using a 488 nm laser pulse for 3.24 ms. Images were acquired for 3 pre-bleaching frames followed by 297 post-bleaching frames at fixed intervals. The fluorescence intensity was quantified by using ImageJ (NIH) and normalized to the mean intensity prior to photobleaching.

### Condensate fusion assay

STAND (50 µM) alone or STAND (50 µM) premixed with EGFP (5 µM), was diluted into 10 mM potassium phosphate buffer (pH 7.5) with 70 mM NaCl and incubated at room temperature for 10 min. Samples were transferred to 35 mm glass-bottom dishes, and fluorescence and differential interference contrast (DIC) images were acquired continuously for 20 min using an Olympus FV3000 confocal microscope.

### Cargo recruitment

Encapsulation efficiency was quantified by measuring unrecruited EGFP in the supernatant. EGFP (1 µM) and STAND (25 µM) were mixed in 10 mM potassium phosphate buffer (pH 7.5) containing the indicated NaCl concentrations or in 10 mM potassium phosphate buffer (pH 7.5, 50 mM NaCl) with the indicated concentrations of urea, 1,6-HD, or glycerol, and incubated at room temperature for 10 min. Samples were centrifuged (15,000g, 15 min, 4 °C). Fluorescence intensity in the supernatant was measured using a microplate reader (SpectraMax iD5, Molecular Devices; excitation 488 nm, emission 535 nm). Encapsulation efficiency was calculated as: Encapsulation efficiency (%) = [1 - FI _(supernatant)_/FI _(without STAND)_] × 100.

### Isolation of mouse primary lung fibroblast

Primary lung fibroblasts were isolated from mice as previously described^47^. Briefly, mice were euthanized and the thoracic cavity was opened to expose the heart and lungs. HBSS (10–20 mL) was injected into the right ventricle to flush blood from the lungs until the tissue appeared pale. Lungs were excised, transferred to a 100 mm dish, and minced using surgical scissors. Minced tissue was transferred to a 1.5 mL tube and incubated with 0.25% trypsin (0.5 mL) at 37 °C for 20 min. Samples were centrifuged (1,000g, 5 min, room temperature) and the supernatant was discarded. The pellet was washed with 1 mL HBSS and centrifuged again (1,000g, 5 min). After discarding the supernatant, the pellets were resuspended in 0.25% trypsin (0.5 mL) and incubated at 37 °C for an additional 20 min. Samples were centrifuged (1,000g, 5 min), the supernatant was discarded, and the final pellet was resuspended in 2 mL fibroblast culture medium and plated in a 6-well plate. Large tissue fragments were discarded.

### Cytotoxicity assay

Cytotoxicity of STAND was assessed using CCK-8. HEK293T, HeLa, and H1299 cells were seeded in 96-well plates (100 µL complete medium per well) and cultured overnight to reach 60–80% confluency. Medium was replaced with 90 µL Opti-MEM and 10 µL phase-separated systems containing the indicated concentrations of STAND, and then cells were incubated for 4 h. STAND-containing medium was removed and cells were cultured in 100 µL fresh complete medium for an additional 20 h. CCK-8 reagent was then added to each well (10% v/v) and incubated for 1 h at 37 °C. Absorbance at 450 nm was measured using a microplate reader. Cell viability was calculated as: Viability (%) = [OD_450_(Treatment) - OD_450_(without cells)]/ [OD_450_ (control) - OD_450_ (without cells)] × 100.

### Intracellular delivery

For protein delivery, cells were seeded on an 8-chambered coverglass system. At 60–80% confluency, medium was replaced with 180 µL Opti-MEM (90 µL for 96-well plates). For low-pH delivery experiments, Opti-MEM was replaced with 10 mM potassium phosphate buffer (pH 4) containing 50 mM NaCl. A delivery mixture (20 µL; 10 µL for 96-well plates) was freshly prepared by combining EGFP (5 µM) and STAND (or variants; 50 µM) in PBS and incubating for 10 min at room temperature. The mixture was then added to cells (final volume 200 µL; 100 µL for 96-well plates). Cells were incubated at 37 °C for 4 h and stained with Hoechst 33342 (10 µg/mL, 5 min, 37 °C). To evaluate delivery of additional cargos, AF488/AF594-IgG, TRIM21 and HNRNPU were delivered into HEK293T cells using the same procedure. Cells were imaged using an Olympus FV3000 confocal microscope, and images were analysed in ImageJ (NIH).

### Intracellular delivery under extreme conditions

#### Heat treatment

EGFP (5 µM) and STAND (50 µM) were mixed in 20 µL PBS and incubated at room temperature for 10 min, then incubated at 57 °C, 72 °C, or room temperature for an additional 10 min. The mixture was immediately added to HEK293T cells in 180 µL Opti-MEM and incubated for 4 h.

For comparison with a commercial protein delivery reagent (PULSin), an EGFP-loaded STAND mixture (1 µM EGFP, 50 μM STAND) was prepared, while the PULSin protein transfection system (1 µM EGFP, 3 µL PULSin) was prepared according to the manufacturer’s instructions. Both mixtures were incubated at 72 °C for 10 min and subsequently added to HEK293T cells (70–80% confluence) in Opti-MEM (180 µL for STAND and 340 µL for PULSin). After 4 h incubation at 37 °C, the medium was replaced with fresh complete growth medium and cells were cultured for an additional 20 h prior to fluorescence analysis.

#### DNA sterilization and delivery

Plasmid DNA (500 ng) and STAND (100 μM) were mixed in 10 µL 10 mM potassium phosphate buffer (pH 7.5) containing 500 mM NaCl, followed by addition of 0.2 µL *E. coli* suspension (1.05 × 10^6^ CFU/mL). For sterilization, the mixtures were heated in boiling water for 10 min and then allowed to cool at room temperature for 10 min. Samples were then diluted with 10 µL ddH_2_O and cooled for a further 10 min before being added to HEK293T cells and incubated for 4 h. For no treatment group, plasmid DNA and STAND were mixed in PBS and maintained at room temperature without heat treatment and bacterial exposure. The delivery medium was subsequently replaced with complete growth medium, and cells were cultured for an additional 44 h prior to fluorescence analysis.

To evaluate whether the commercial reagent Lipofectamine 3000 (Lipo3000) could withstand boiling conditions similar to STAND, Lipofectamine 3000 transfection complexes (300 ng plasmid) were prepared according to the manufacturer’s instructions, heated at 100 °C for 10 min, and cooled at room temperature for 20 min prior to addition to cells. Transfection efficiency was assessed 36 h post-transfection.

#### Freeze-thaw

EGFP (5 μM) and STAND (50 μM) were mixed in PBS (20 µL) and subjected to 15 cycles of freezing in liquid nitrogen and thawing at room temperature. The treated mixture was then added to HEK293T cells for a 4 h incubation prior to imaging.

#### Drying

EGFP (5 μM) and STAND (50 μM) were mixed in 20 µL PBS and air-dried completely by natural evaporation. The dried material was redissolved in 20 µL ddH_2_O and immediately added to HEK293T cells for a 4 h incubation prior to imaging.

To compare the protein delivery efficiency of STAND and PULSin under this condition, STAND–EGFP and PULSin–EGFP formulations (each containing 1 µM EGFP) were prepared as described above, air-dried to completion by ambient evaporation, and redissolved in ddH₂O (20 µL for STAND; 60 µL for PULSin). Reconstituted formulations were applied immediately to HEK293T cells. After 4 h, the medium was replaced with fresh complete growth medium and cells were cultured for an additional 20 h prior to analysis.

Additionally, the plasmid transfection efficiencies of STAND and Lipo3000 was evaluated under dehydration conditions. Transfection complexes (300 ng plasmids with 100 μM STAND in PBS or 0.6 µL Lipo3000 in Opti-MEM) were prepared as previously described and dried via ambient evaporation. The resulting materials were reconstituted in ddH_2_O (20 µL for STAND and 30 µL for Lipo3000) and immediately applied to HEK293T cells. After a 4 h incubation, the medium was replaced with fresh culture medium for an additional 30 h.

Following incubation for the indicated times, cellular uptake was analyzed using an Olympus FV3000 confocal microscope.

### Protein delivery in vivo

A 10 µL mixture consisting of 25 µM EGFP and 500 µM STAND, or PBS alone, was intrathecally injected into C57BL/6 mice. Mice were subjected to cardiac perfusion 18 h post-injection, and spinal cords were harvested and cryosectioned. Fluorescence was imaged using an Olympus FV3000 confocal microscope with a 20× objective.

### STAND uptake mechanism study

To probe uptake pathways, HEK293T cells (60–80% confluence) were treated in Opti-MEM with one of the following inhibitors: EIPA (40 µM), wortmannin (100 nM), cytochalasin D (1 µM), chlorpromazine (10 µM), ML141 (4 µM), or MβCD (2 mM). EGFP-loaded STAND (20 µL, prepared as described above) was added, and cells were incubated for 4 h at 37 °C before imaging. For temperature inhibition, cells were incubated at 4 °C for 2 h following the addition of EGFP-loaded STAND. After the initial observation, the culture was incubated at 37 °C for 30 min and observed again. All fluorescence images were acquired using an Olympus FV3000 confocal microscope, and delivery efficiency was quantified using ImageJ (NIH).

### Statistics and reproducibility

All experiments were repeated at least three times. Data are presented as mean ± s.d. Statistical significance was evaluated using a two-sided Student’s t-test when only two groups were compared. For experiments in which each sample group was normalized to its paired control, a paired ratio t-test was used. All microscopy experiments were repeated independently at least three times with consistent results.

## Data availability

All relevant data supporting the findings of this study are available within the paper, the Extended Data files, the Supplementary Information, and Source data. Data are available from the corresponding author on request.

## Acknowledgments

This work was supported by the National Natural Science Foundation of China 82101509 and 32370747 to G.W. We thank Wei Yin, Zhaoxiaonan Lin from Core Facilities, and Cheng Ma from Center for Cryo-Electron Microscopy, Zhejiang University School of Medicine for their technical support.

## Author contributions

G.W. conceived and supervised the project. Y.O., S.L. and R.W. performed experiments. G.L. analyzed protein structure. G.W. wrote the initial draft of the manuscript. R.Z. participated in the concept articulation and revised the manuscript. All authors contributed to manuscript revision.

---

**Extended Data Fig. 1.**
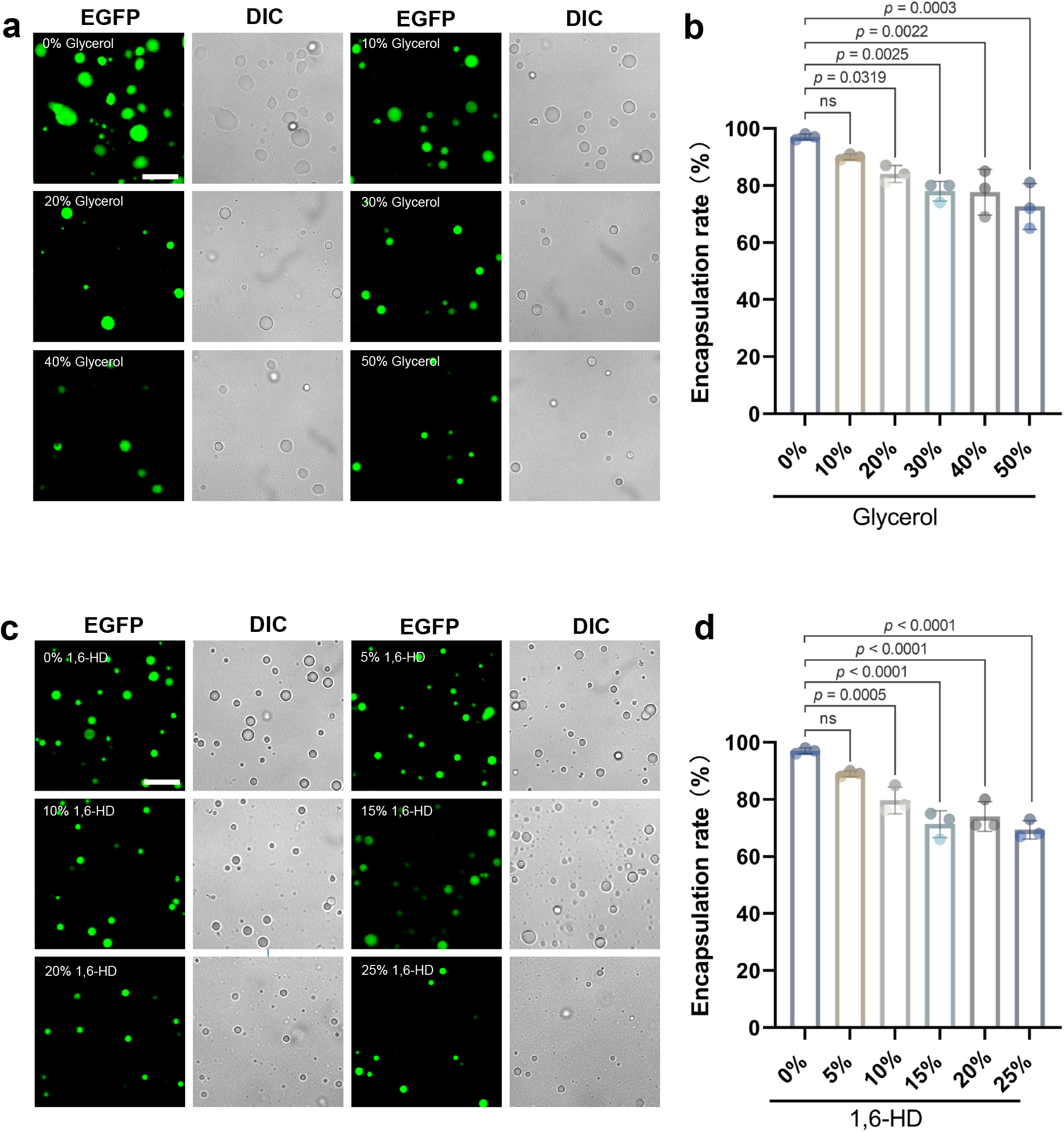
Cosolvent tolerance of cargo encapsulation by STAND condensates. **a,c,** Representative confocal fluorescence images showing EGFP (5 µM) recruitment into STAND (50 µM) condensates in the presence of the indicated concentrations of glycerol (a) or 1,6-hexanediol (c). **b,d,** Encapsulation efficiency quantified from EGFP fluorescence in the supernatant after centrifugation for glycerol (b) and 1,6-hexanediol (d). Statistics in b and d were analyzed using an ordinary one-way ANOVA with multiple comparisons test (ns, not significant). Data are presented as mean± s.d. Scale bars, 10 µm.

**Extended Data Fig. 2.**
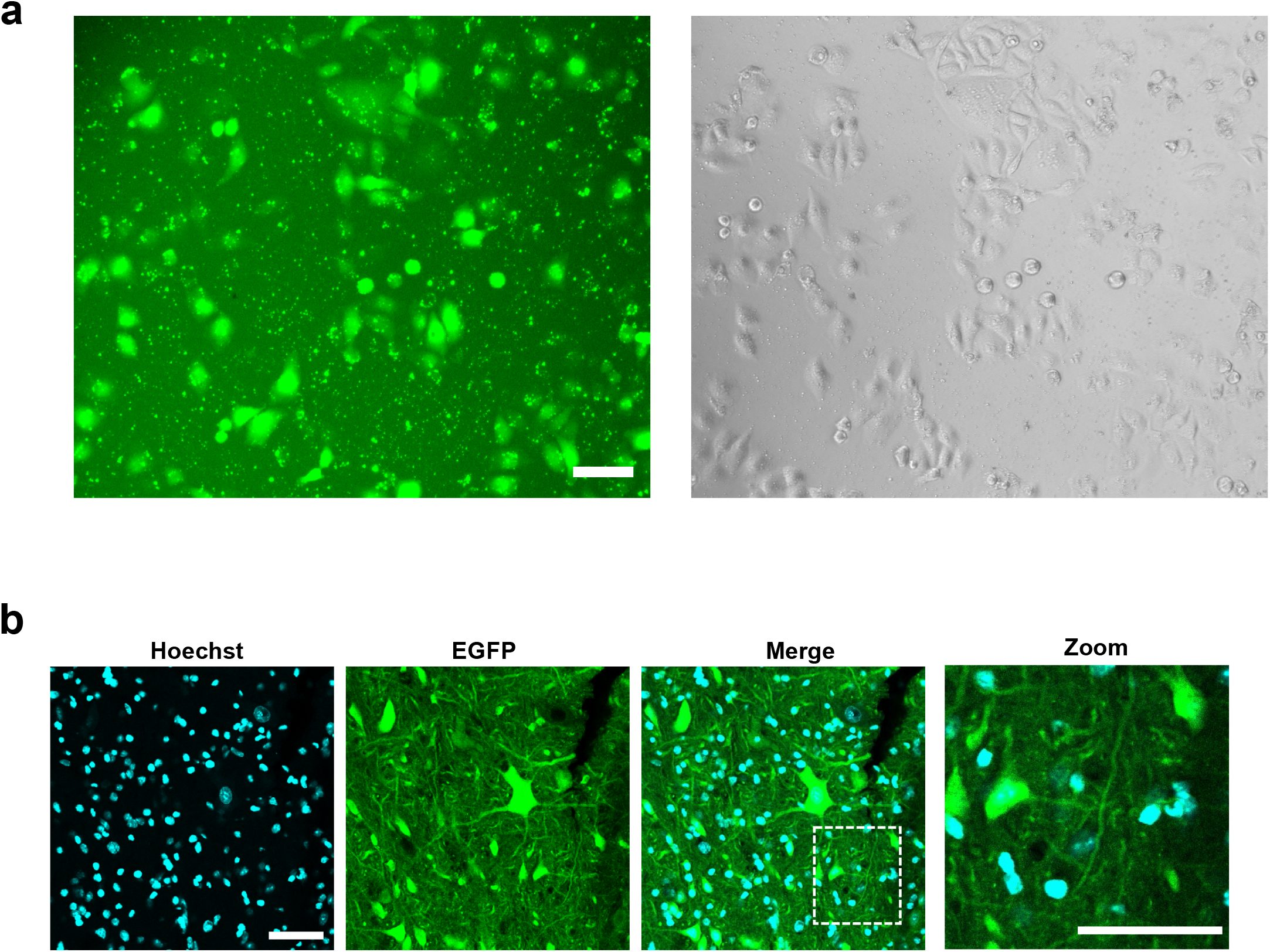
Protein delivery in cell lines and in vivo. **a**, Representative images of HeLa cells treated with EGFP (5 µM)-loaded STAND (50 µM) for 6 h. **b**, Representative confocal fluorescence images showing the protein delivery in vivo after intrathecal injection of EGFP (25 µM)-loaded STAND (500 µM) condensates. Boxed region is shown at higher magnification (right). Scale bars, 100 µm (a); 50 µm (b).

**Extended Data Fig. 3.**
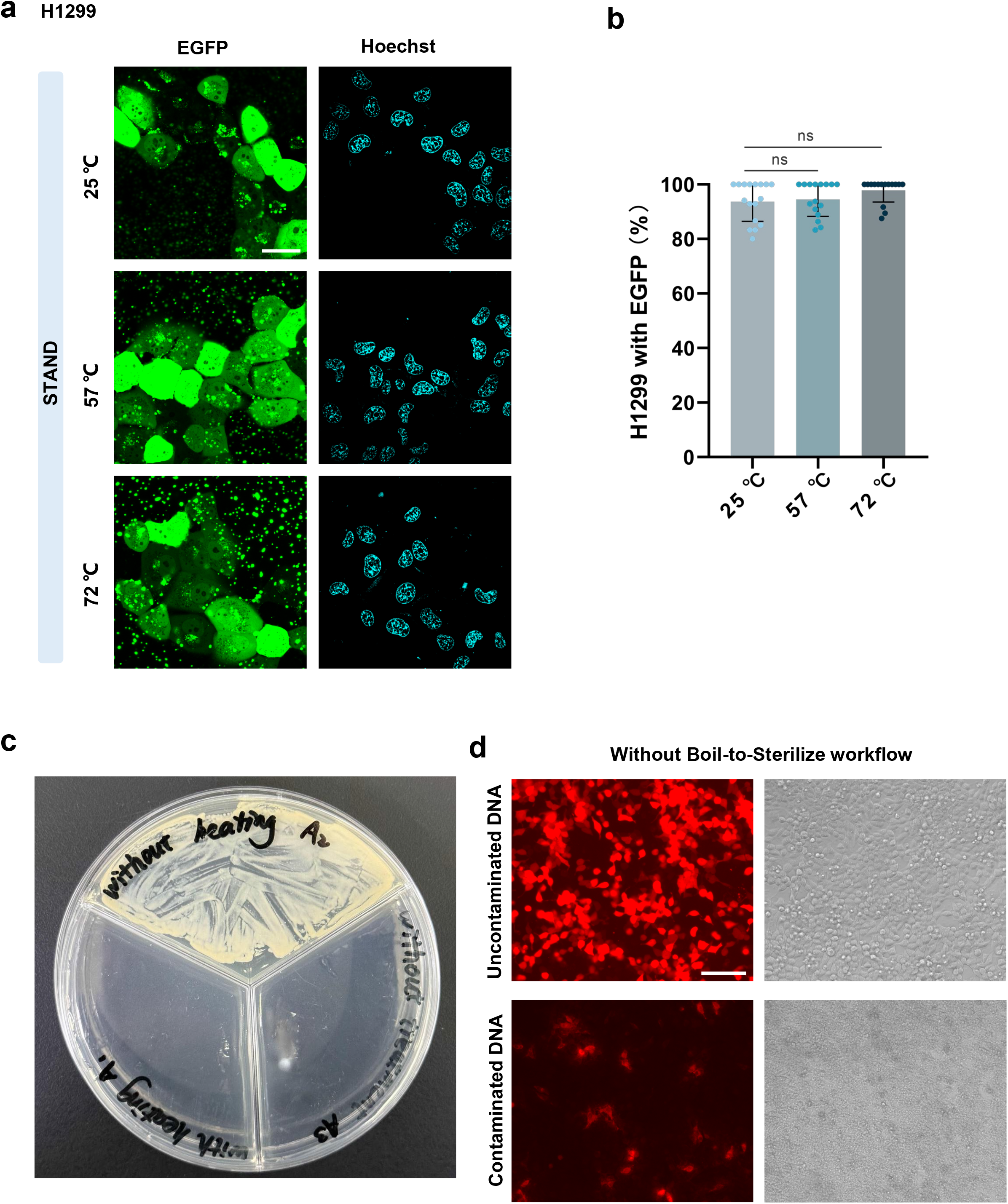
Heat tolerance of protein delivery and boiling sterilization of bacteria-contaminated formulations. **a,b,** Representative confocal fluorescence images (a) and quantification (b) of EGFP-positive H1299 cells after 4 h incubation with EGFP (5 µM)-loaded STAND (50 µM) formulations pre-heated at 57 °C or 72 °C for 10 min (mean ± s.d.). For statistical analysis, a two-tailed unpaired t-test was performed (ns, not significant). **c,** Sterilization assay for bacteria-spiked formulations. Agar plates seeded with culture supernatants collected from mammalian cells transfected with bacteria-spiked STAND formulations for 48 h, comparing 100 °C treatment (A1) versus untreated (A2); A3 shows uncontaminated controls. Plates were imaged after incubation to assess bacterial outgrowth. Plates indicate elimination of bacterial growth following 100 °C treatment. **d,** Consequence of omitting boiling sterilization. Representative fluorescence (mCherry reporter) and bright-field images of cells transfected by 50 µM STAND with unspiked (corresponding to A3 condition in (c)) versus *E.coli*-spiked DNA formulations (corresponding to A2 condition in (c)), showing visible bacterial contamination and marked loss of viable cells in the spiked condition. Scale bars, 40 µm (a); 100 µm (b).

**Extended Data Fig. 4.**
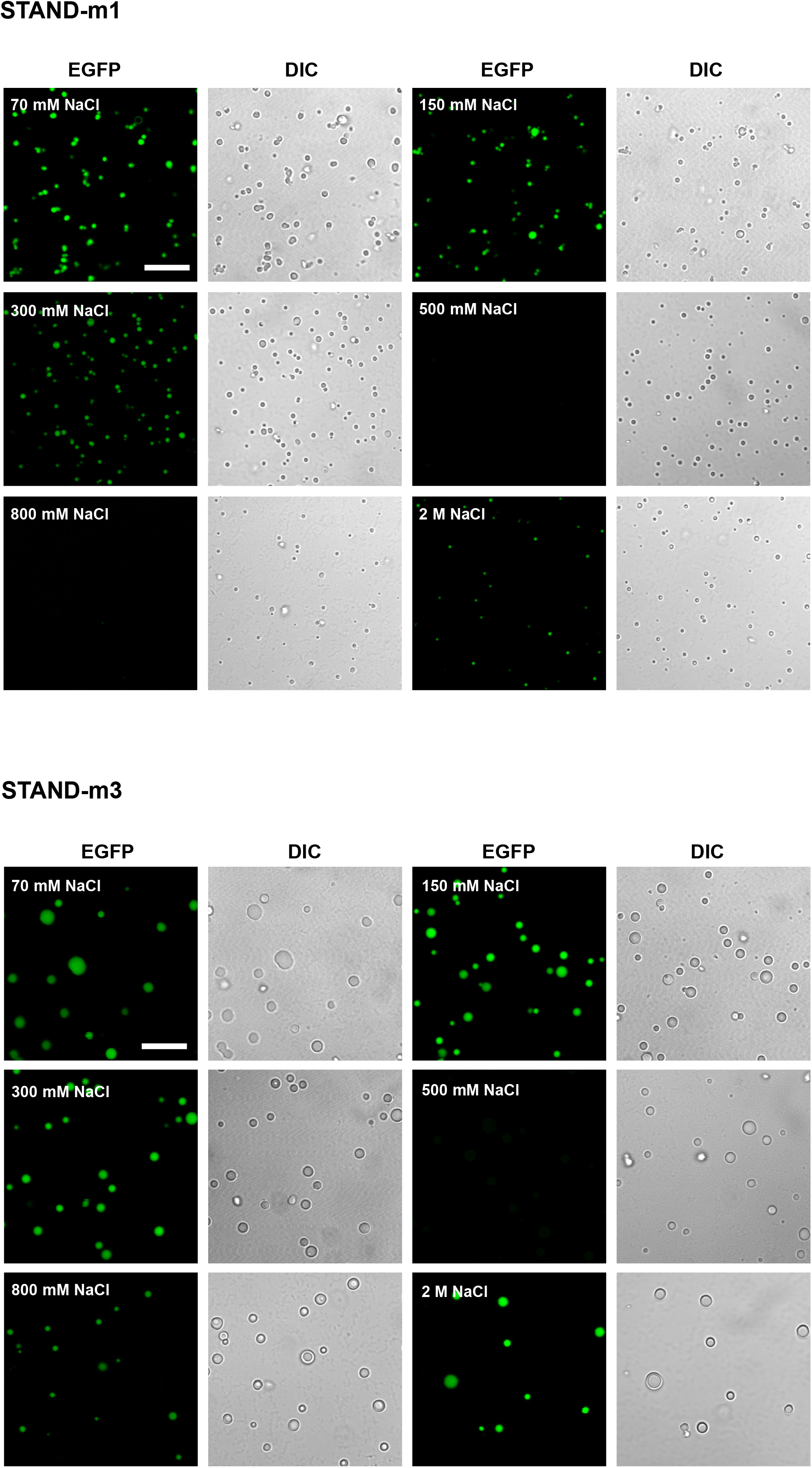
Salt-dependent cargo protein recruitment by STAND variants with comparatively high-level positive charges STAND-m1 and STAND-m3. Representative confocal fluorescence images showing 5 µM EGFP partitioning into condensates formed by the indicated STAND variants (50 µM) in 10 mM potassium phosphate buffer (pH 7.5) across NaCl concentrations. Scale bars, 10 µm.

**Extended Data Fig. 5.**
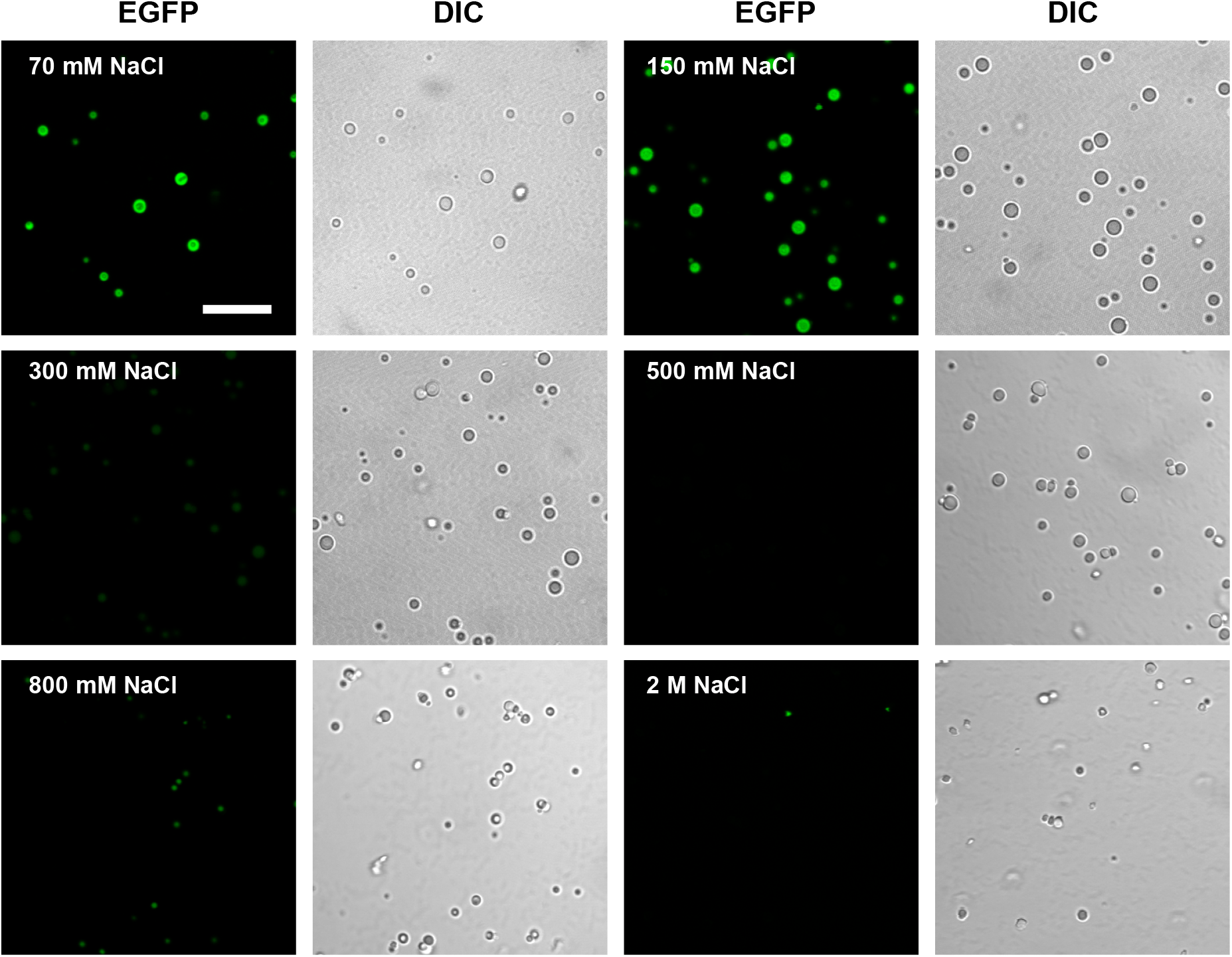
Salt-dependent cargo protein recruitment by STAND variants with comparatively medium-level positive charges STAND-m4. Representative confocal fluorescence images showing 5 µM EGFP partitioning into condensates formed by 50 µM STAND-m4 in 10 mM potassium phosphate buffer (pH 7.5) across NaCl concentrations. Scale bars, 10 µm.

**Extended Data Fig. 6.**
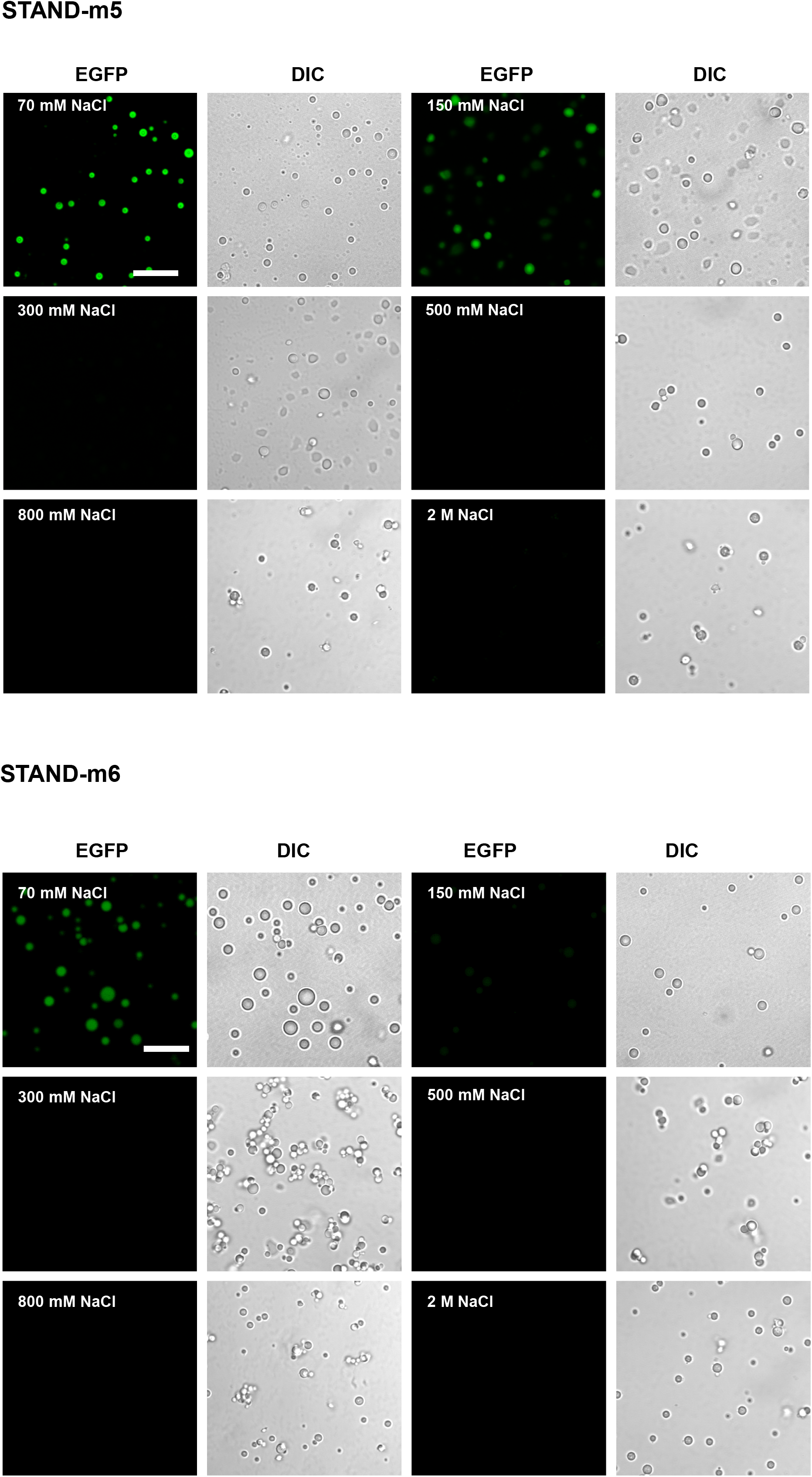
Salt-dependent cargo protein recruitment by STAND variants with comparatively low-level positive charges STAND-m5 and STAND-m6. Representative confocal fluorescence images showing 5 µM EGFP partitioning into condensates formed by the indicated STAND variants (50 µM) in 10 mM potassium phosphate buffer (pH 7.5) across NaCl concentrations. Scale bars, 10 µm.

**Extended Data Fig. 7.**
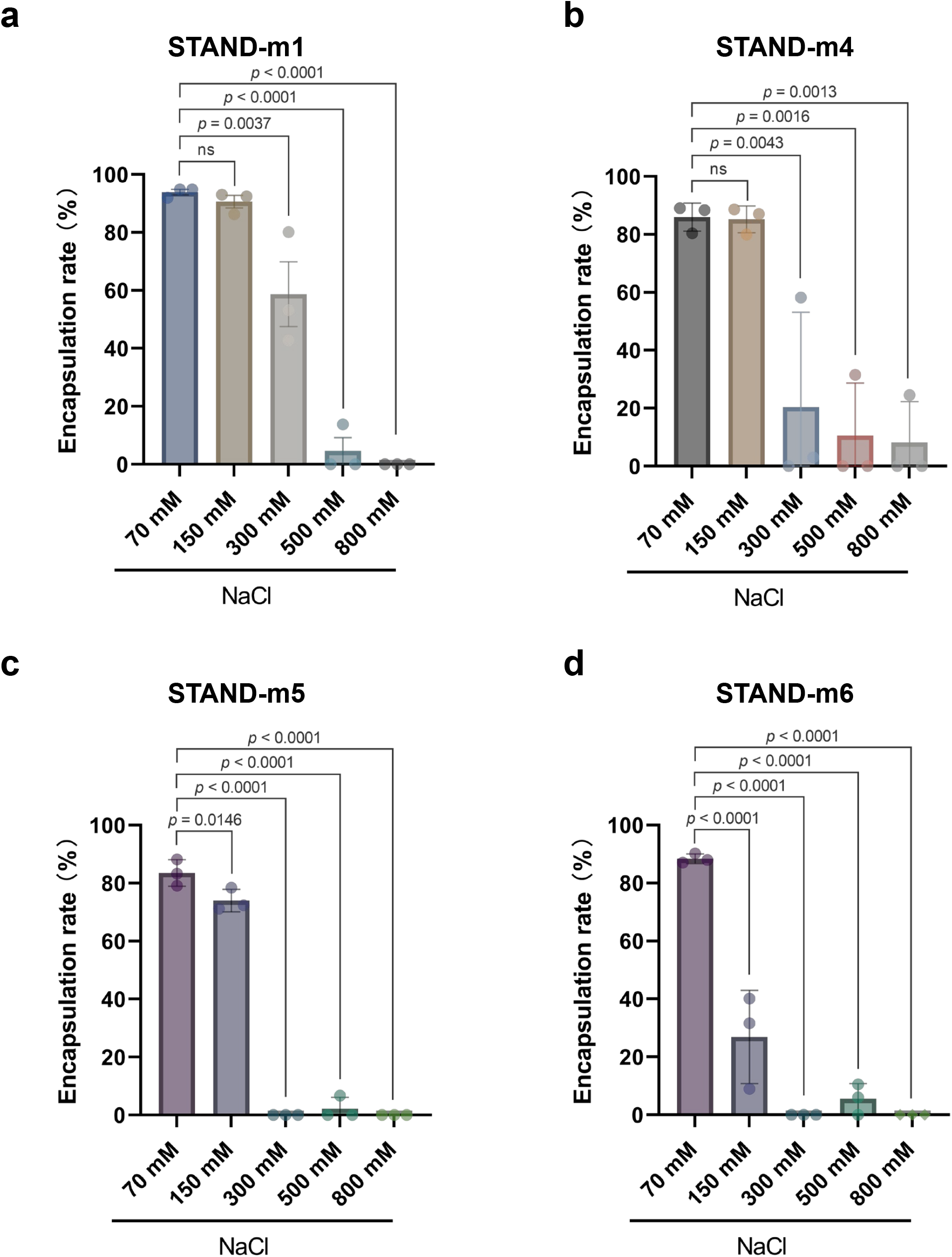
STAND variant encapsulation efficiencies across salt conditions. Encapsulation efficiency for 25 µM STAND-m1 (a), STAND-m4 (b), STAND-m5 (c) and STAND-m6 (d), quantified from EGFP fluorescence in the supernatant after centrifugation across NaCl conditions. Statistics were analyzed using an ordinary one-way ANOVA with multiple comparisons test (ns, not significant). Data are presented as mean± s.d.

**Extended Data Fig. 8.**
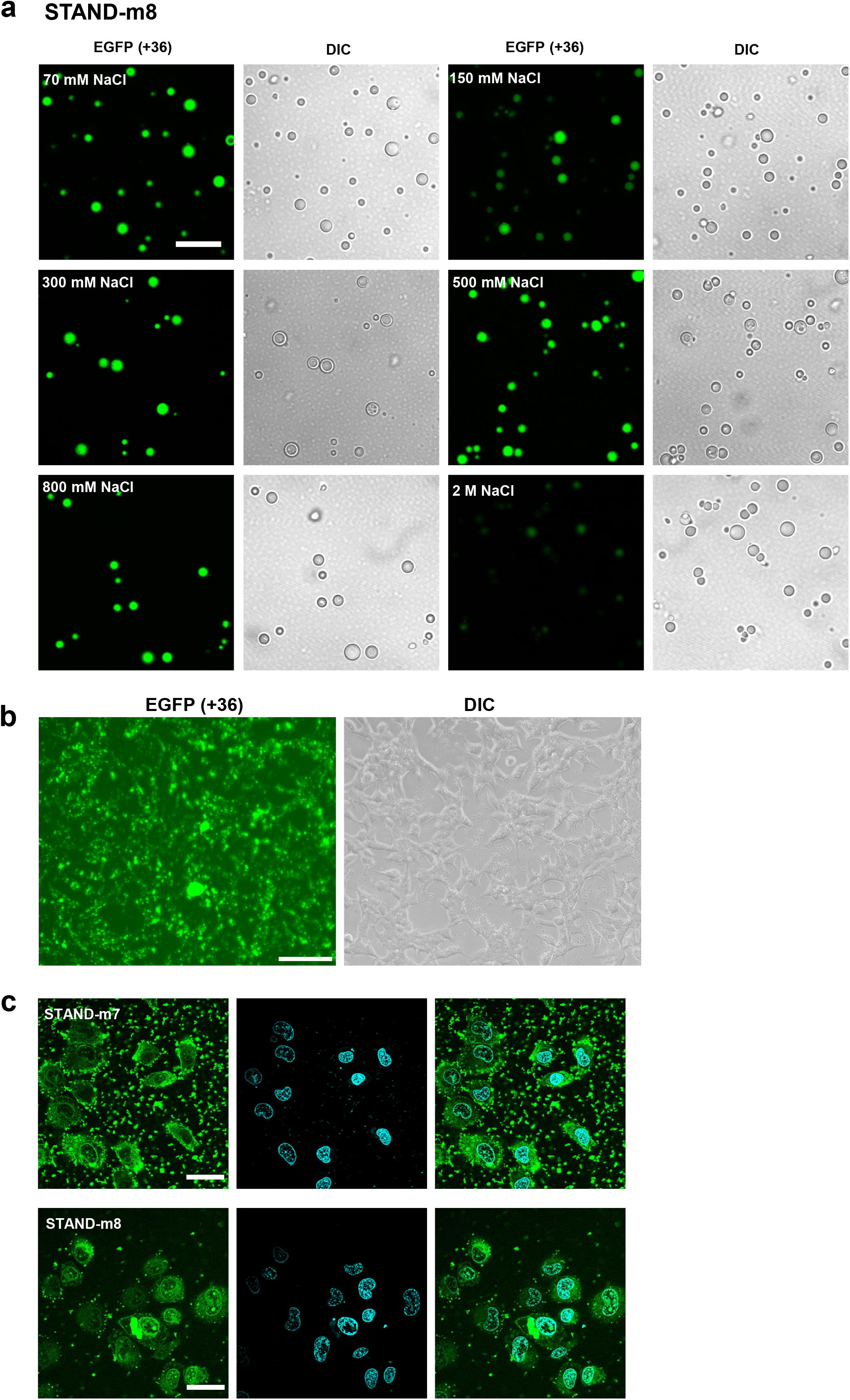
Charge-tuned encapsulation and delivery under high salt and acidic pH. **a,** Representative confocal fluorescence images of 50 µM STAND-m8 condensates loaded with GFP(+36) in 10 mM potassium phosphate buffer (pH 7.5) across NaCl concentrations. **b,** Representative images of intracellular delivery using GFP(+36)-loaded STAND-m8. **c,** Representative confocal fluorescence images showing delivery into H1299 cells at pH 4 using 50 µM STAND-m7 (top) or STAND-m8 (bottom) at pH 4 cell culture conditions where condensates carry net positive charge. Scale bars, 10 µm (a); 100 µm (b); 40 µm (c).

**Extended Data Fig. 9.**
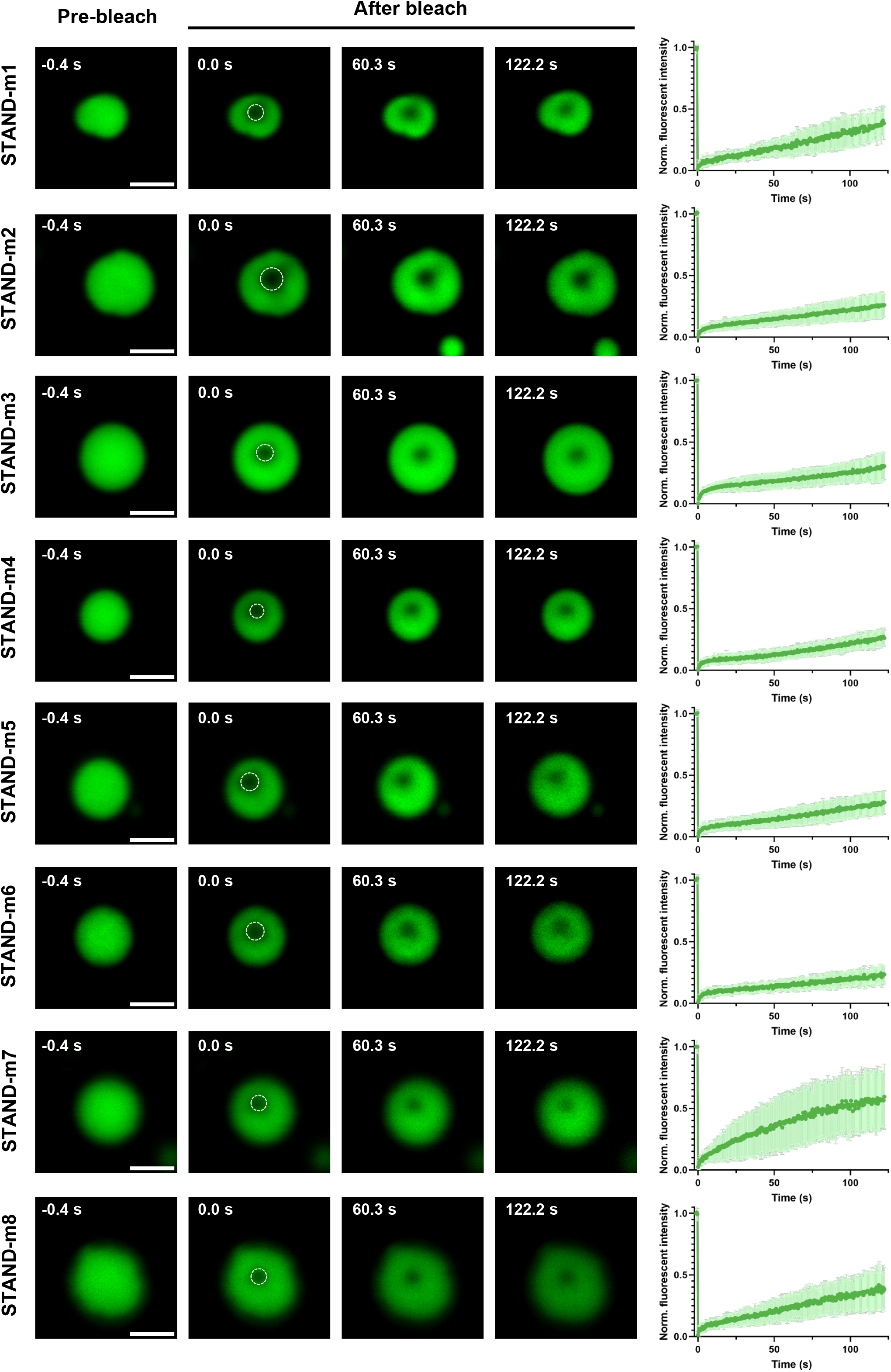
FRAP dynamics of cargo-loaded STAND variants. Representative pre-/post-bleach images (left) and recovery curves (right) for the indicated STAND variants. Scale bars, 1 µm.

**Extended Data Fig. 10.**
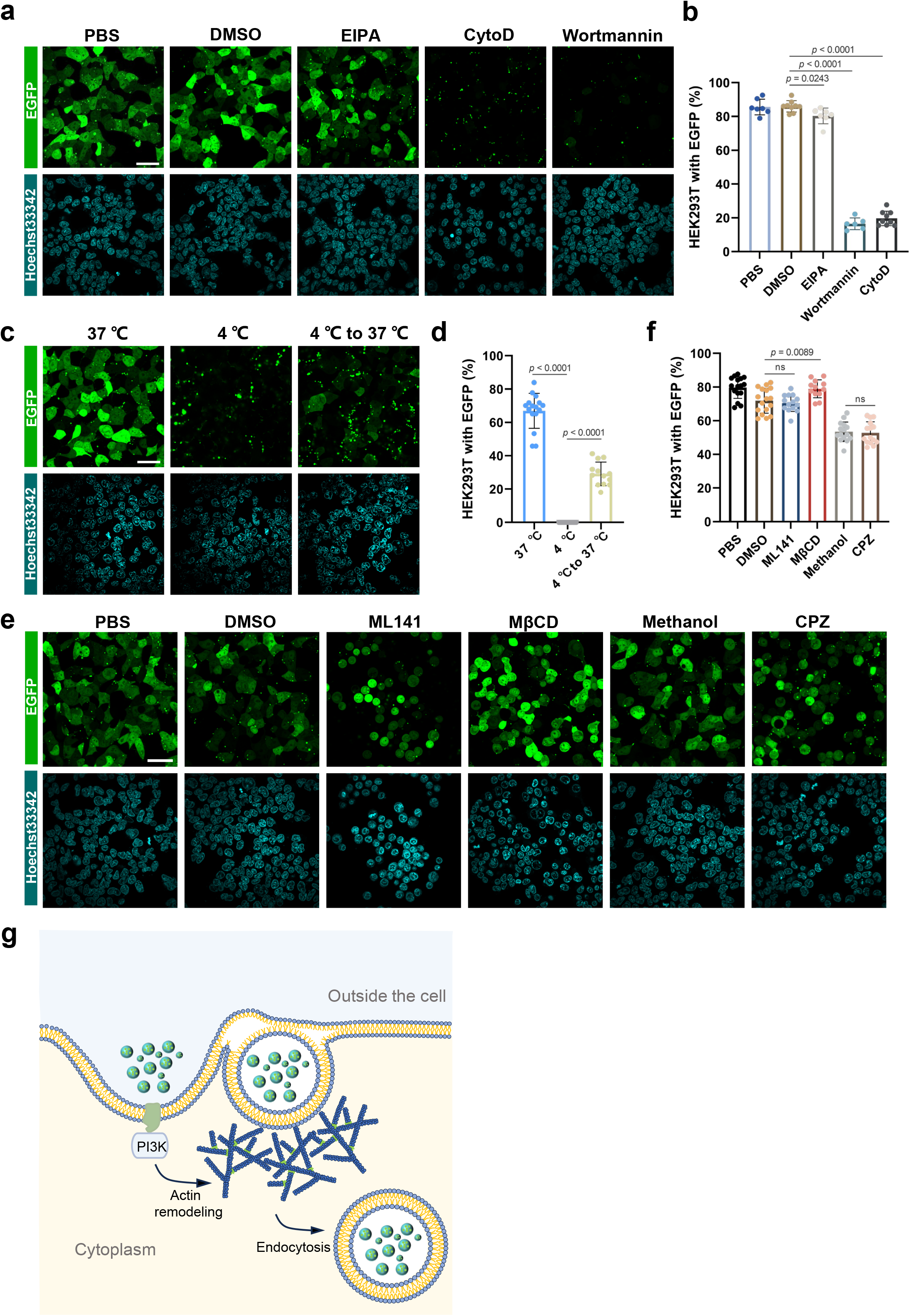
STAND uptake depends on actin remodelling and PI3K signalling. **a,b,** Representative confocal fluorescence images (a) and quantification (b) of EGFP-positive HEK293T cells following pretreatment with EIPA, cytochalasin D (CytoD), wortmannin or DMSO control prior to incubation with EGFP (5 µM)-loaded STAND (50 µM). **c,d,** Temperature dependence of uptake: EGFP-positive cells are not detected after incubation at 4 °C for 2 h, but EGFP signal appears after subsequent incubation at 37 °C for 30 min (c), with corresponding quantification (d). **e,f,** Representative confocal fluorescence images (e) and quantification (f) showing the effects of additional endocytic inhibitors (as indicated) on cytosolic EGFP delivery. **g,** Working model consistent with inhibitor profiling and temperature dependence: cell-surface association of STAND promotes PI3K-dependent actin remodelling and uptake, enabling cytosolic delivery of cargo. Statistical analysis: panels b and d, ordinary one-way ANOVA with multiple comparisons; panel f, two-tailed unpaired t-test. ns, not significant. Data are presented as mean ± s.d. Scale bars, 40 µm.

